# *AHDC1* perturbations are associated with discordant transcriptional and translational responses and chromatin alterations at nucleolar ribosomal DNA loci

**DOI:** 10.64898/2026.12.19.775474

**Authors:** Lorenzo Graziani, Silvana Bochicchio, Aurora Mazzetti, Ludovica Liotti, Alessandra Poma, Amisha Aparupa, Alessandro Ferrando, Mariagrazia Volpe, Elena Petrini, Sara Finaurini, Antonello Mallamaci, Alessia Soldano, Francesca Persichetti, Alessia Indrieri, Stefan Schoeftner, Stefano Gustincich, Gloria Ros, Remo Sanges

## Abstract

*The AHDC1* gene encodes a putative chromatin associated factor responsive to retinoic acid and is mutated in Xia-Gibbs syndrome (XIGIS), a rare neurodevelopmental disorder whose molecular basis is poorly understood. We investigated *AHDC1* function by combining silencing experiments in proliferating neuronal like SH-SY5Y cells with reanalysis of public multiomic datasets from differentiating *AHDC1* mutant human embryonic stem cells (hESCs) using the T2T-CHM13 reference genome. *AHDC1* silencing results in the upregulation of ribosome and MYC associated transcriptional programs and promotes cell proliferation, while causing a modest reduction in global protein synthesis and nuclear size. Responsive genes are also enriched among MeCP2 targets and are associated with distinct promoter chromatin states. We show that AHDC1 is preferentially enriched in perinucleolar regions and associates with the heterochromatin proteins HP1α and HP1β, although ChIPseq reveals no detectable HP1 redistribution following its depletion. Input libraries instead show increased coverage over ribosomal DNA (rDNA) clusters and ATACseq analysis shows increased rDNA accessibility in differentiating *AHDC1* mutant hESCs. Combined with the transcriptional activation of ribosome associated gene programs, these findings identify rDNA chromatin and nucleolar organization as components of the cellular response to *AHDC1* perturbation. Our data are consistent with a model in which AHDC1 contributes to chromatin organization and constrains regulatory access to permissive genomic regions, with MYC, MeCP2 and nucleolar programs emerging as prominent readouts of its perturbation.

## INTRODUCTION

*AHDC1* was identified in 2014 as the causative gene of Xia-Gibbs syndrome (XIGIS; OMIM #615829), a rare autosomal dominant neurodevelopmental disorder characterized by developmental delay, intellectual disability, hypotonia, speech impairment, and variable autism-like features (Xia et al. 2014). Subsequent studies established a broader multisystem phenotype, with variable neurological, musculoskeletal, and other developmental abnormalities (Jiang et al. 2018; Ritter et al. 2018; Murdock et al. 2019). Most reported pathogenic variants result in protein truncation, although missense variants have also been described (Jiang et al. 2018; Gumus 2020; Khayat et al. 2021a). Because the *AHDC1* coding sequence is contained within a single exon, transcripts carrying truncating variants may escape nonsense mediated decay, raising the possibility that truncated proteins contribute to disease pathogenesis (Schoenberg and Maquat 2012; Khayat et al. 2021b). Thus, despite the established genetic basis of XIGIS, the molecular mechanisms linking AHDC1 dysfunction to its diverse manifestations remain incompletely understood.

The broad phenotypic spectrum associated with *AHDC1* mutations suggests involvement in fundamental regulatory processes rather than a pathway restricted to a single tissue (Jiang et al. 2018; Ritter et al. 2018). Consistent with this possibility, *AHDC1* disruption alters lineage specification and tissue maturation in human embryonic stem cell differentiation models, in which *AHDC1* expression increases following treatment with retinoic acid (RA) and bone morphogenetic protein 4 (BMP4) (Collier et al. 2022). Mouse models further implicate AHDC1 in both developmental and metabolic homeostasis. Whereas chimeric mutants generated by CRISPR exhibit severe developmental abnormalities, mice carrying a heterozygous deletion encompassing the entire coding exon are viable but develop obesity, reduced energy expenditure, and metabolic dysfunction (Collier et al. 2022; Li et al. 2023). These findings, together with the broad tissue expression of *AHDC1* (Bochicchio et al. 2025), raise the question of whether its developmental and physiological roles reflect more general cellular functions that extend beyond lineage specification.

*AHDC1* encodes a nuclear protein of 1,603 amino acids with two reported AT-hook motifs and a PDZ binding motif at its C-terminus, but no recognizable catalytic domains (Xia et al. 2014; Khayat et al. 2021b; Bochicchio et al. 2025). AT-hook proteins frequently participate in chromatin organization through interactions with AT-rich DNA and factors associated with chromatin (Reeves and Nissen 1990; Aravind and Landsman 1998; Hock et al. 2007). Computational analyses predict extensive intrinsic disorder and a high propensity for phase separation, suggesting that AHDC1 may contribute to nuclear organization through multivalent, context dependent molecular interactions (Bochicchio et al. 2025). Chromatin profiling and studies of protein interactions further support a role in chromatin regulation (Collier et al. 2022; Shalaby et al. 2011). Notably, ectopically expressed wildtype *AHDC1* forms discrete nuclear *foci* around nucleoli and elsewhere in the nucleoplasm, whereas some truncating variants associated with disease accumulate within nucleoli (Khayat et al. 2021b). These observations suggest a spatial relationship between AHDC1 and compartments associated with the nucleolus, but its functional significance and connection to gene regulation by AHDC1 remain unresolved.

The nucleolus is the largest membraneless nuclear compartment and a central site of ribosomal RNA (rRNA) transcription, processing, and ribosomal subunit assembly (McStay 2016). Beyond ribosome biogenesis, it functions as a regulatory hub that responds to cellular stress. Its dynamic organization supports molecular exchange with the surrounding nucleoplasm, while mechanisms activated by stress can selectively recruit and immobilize regulatory proteins (Audas et al. 2012; Shetty and Dolega 2026). Nucleolar organization is closely linked to ribosomal DNA (rDNA) arrays and their surrounding sequences on the short arms of acrocentric chromosomes (McStay 2016). The repetitive nature of these regions and their incomplete representation in earlier reference assemblies have historically limited their integration into analyses of chromatin across the genome (Treangen and Salzberg 2012). The Telomere to Telomere human reference assembly, T2T-CHM13, substantially expands the representation of these genomic compartments, including acrocentric short arms containing rDNA and other regions rich in repetitive sequences (Nurk et al. 2022). This advance provides a framework for extending the investigation of chromatin associated with AHDC1 beyond conventionally analyzed regions to genomic environments involved in nucleolar organization.

Here, we combine cellular, chromatin, transcriptomic, proteomic and imaging approaches to investigate the consequences of AHDC1 depletion in proliferating SH-SY5Y cells maintained without induction of differentiation. We integrated these experiments with publicly available multiomic datasets from a model of keratinocyte differentiation using human embryonic stem cells (hESCs) in which *AHDC1* was mutated using CRISPR (Collier et al. 2022). Using the T2T-CHM13 reference assembly, we extended the analyses to repetitive genomic regions poorly represented in earlier references. Across these complementary systems, we examined the relationships among signals associated with chromatin, transcriptional programs, nucleolar organization, protein synthesis, cellular growth and proliferation. This approach addresses the general cellular functions of AHDC1 and provides a foundation for investigating how their perturbation contributes to the molecular and cellular pathology of Xia-Gibbs syndrome.

## RESULTS

### Characterization of AHDC1 localization and its depletion in proliferating SH-SY5Y cells

To establish a suitable cellular system for investigating *AHDC1* function, we used proliferating SH-SY5Y neuroblastoma cells as a human model with neuronal characteristics. These cells retain key neuronal features while providing a well characterized and experimentally tractable *in vitro* system (Kovalevich and Langford 2013). Biochemical fractionation followed by western blot analysis shows that endogenous AHDC1 is predominantly enriched in the nuclear fraction, using H2AX as a nuclear marker, whereas no detectable AHDC1 signal is observed in the cytosolic fraction, marked by vinculin (Supplemental Fig. S1A). Confocal immunofluorescence analysis of endogenous AHDC1 further reveals a broad nucleoplasmic distribution (Fig. 1A). Alongside a diffuse nuclear signal, AHDC1 forms discrete *puncta* of higher intensity. Co-staining with the nucleolar marker fibrillarin (FBL) suggests that these *puncta* are preferentially located at the nucleolar periphery. The presence of endogenous AHDC1 positive nuclear *puncta* is consistent with patterns previously reported in ectopic overexpression systems (Khayat et al. 2021b). To quantify this spatial distribution, we analyzed the position of bright AHDC1 voxels relative to FBL positive nucleolar regions. The fraction of bright AHDC1 voxels is highest in close proximity to the nucleolus and decreases significantly with increasing distance (*p* = 0.009 comparing distance 0-1 *vs* >5; Fig. 1B), confirming that AHDC1 is preferentially concentrated in perinucleolar regions.

**Figure 1.**
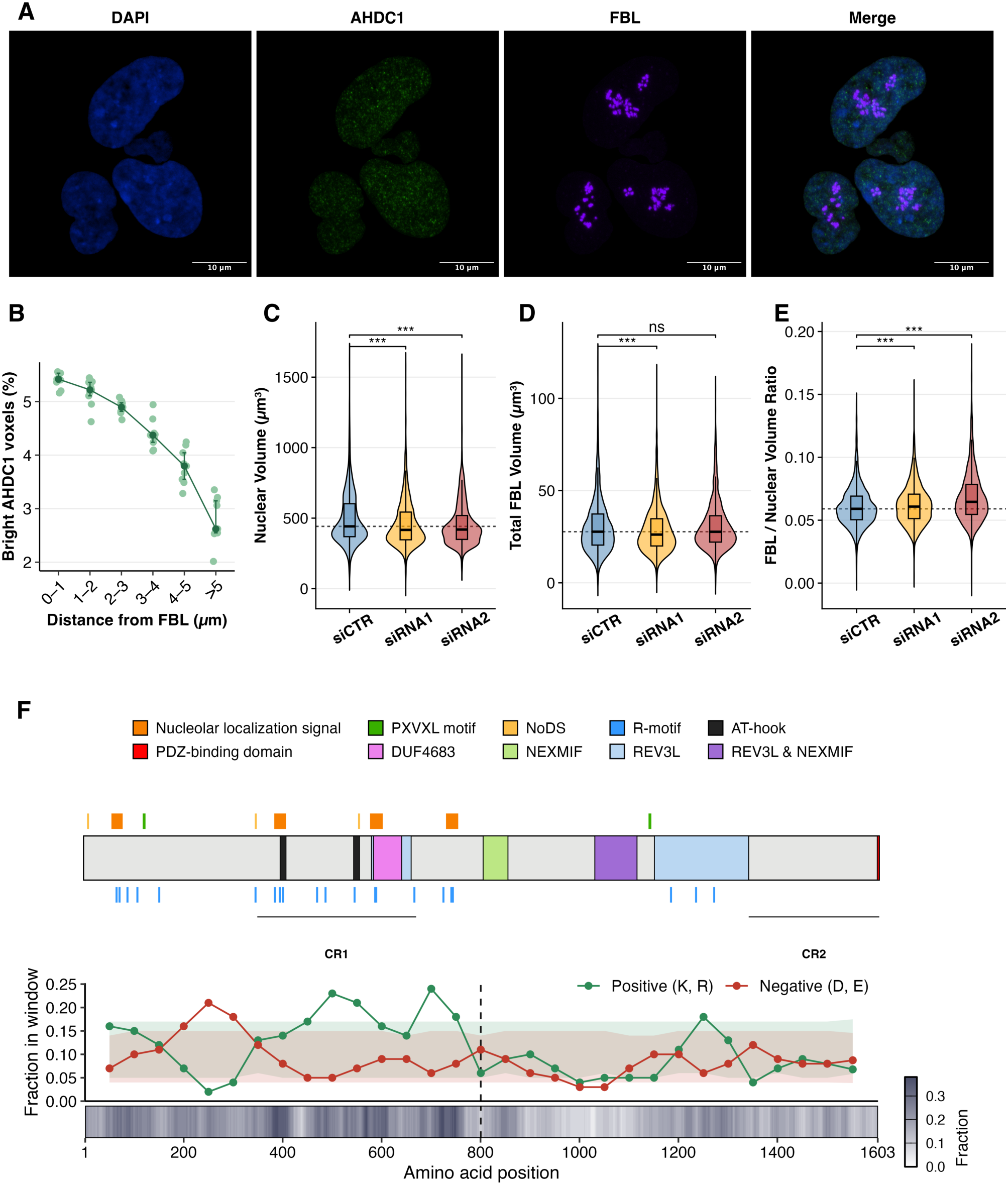
AHDC1 localizes to perinucleolar regions and its depletion alters nuclear and nucleolar morphology. (A) Representative confocal images of DAPI (blue), endogenous AHDC1 (green) and fibrillarin (FBL; magenta) in proliferating SH-SY5Y cells, with merge. Scale bars, 10 µm. (B) Percentage of bright AHDC1 voxels in each distance interval from the nearest FBL-positive voxel. Light dots, individual measurements; dark dots and line, mean; error bars, dispersion around the mean. (C–E) Nuclear volume (C), total FBL-positive volume per nucleus (D) and FBL-to-nuclear volume ratio (E) in SH-SY5Y cells transfected with a non-targeting siRNA (siCTR) or with one of two independent AHDC1 siRNAs (siRNA1, siRNA2). Violins show single-nucleus distributions with box plots (median and interquartile range); dashed line, siCTR median. Statistical comparisons are versus siCTR. (ns) p > 0.05; (***) p < 0.001. (F) Schematic of human AHDC1 (1,603 amino acids; UniProt Q5TGY3). Colored boxes mark the AT-hooks, the predicted nucleolar localization signals and the candidate nucleolar detention signals (NoDS). They also mark the HP1-interacting PxVxL motif, the DUF4683 domain, the regions similar to NEXMIF and REV3L, and the C-terminal PDZ-binding domain. Blue ticks, R-motifs (R-X₀₋₂-R); CR1 and CR2, conserved regions. (Middle) Fraction of positively (K, R; green) and negatively (D, E; red) charged residues in 100-residue windows with a 50 residue step. Shaded bands, range expected from 10,000 permuted sequences; dashed line, boundary between the N-terminal (1–800) and C-terminal (801–1,603) halves. (Bottom) Fraction of charged residues in a centered 50-residue sliding window with 1 residue step.

To investigate *AHDC1* function in proliferating cells without induction of differentiation, we performed siRNA mediated depletion in SH-SY5Y cells maintained under standard growth conditions. We used two independent siRNAs targeting distinct regions of the *AHDC1* transcript. RT-qPCR and western blot analyses confirm efficient depletion of *AHDC1* mRNA and protein, respectively, with both siRNAs, supporting the robustness of the experimental approach used throughout this study (Supplemental Fig. S1B and S1C). We then assessed nuclear and nucleolar morphology by immunofluorescence, using DAPI to define nuclear volume and FBL to identify the nucleolar compartment in control cells and cells treated with siRNA1 or siRNA2. Quantification of DAPI positive volume reveals a significant and reproducible reduction in nuclear volume following AHDC1 depletion with both independent siRNAs (siRNA1 *p* = 1.61×10^-11^; siRNA2 *p* = 3.83×10^-11^; Fig. 1C). In addition, FBL positive nucleolar volume shows a modest reduction with a concordant trend across the two siRNAs, reaching significance only for siRNA1 (siRNA1 *p* = 0.0004; siRNA2 *p* = 0.12; Fig. 1D). Accordingly, the ratio of FBL positive nucleolar volume to total nuclear volume is significantly increased in both AHDC1 depleted conditions (siRNA1 *p* = 7×10^-04^; siRNA2 p = 1.16 × 10^-29^; Fig. 1E), indicating that the FBL positive nucleolar compartment occupies a larger fraction of the nucleus following AHDC1 depletion. Overall, these effects are modest but reproducible and indicate that AHDC1 depletion alters the relative dimensions of the nuclear and nucleolar compartments in proliferating cells.

### Sequence features in the N-terminal half of AHDC1 are consistent with nucleolar targeting

AHDC1 is predicted to be a largely intrinsically disordered protein with a significant propensity for phase separation (Bochicchio et al. 2025). To identify sequence features that may contribute to nucleolar targeting, we analyzed the distribution of charged residues and of known nucleolar targeting motifs along the protein (Supplemental Table S1; Fig. 1F). Charged residues are unevenly distributed. They make up 24.1% of residues 1-800 but only 15.7% of residues 801-1,603, a difference never observed in 10,000 shuffles of the sequence (z-score > 4, *p* < 0.001). Consistent with this, computational analyses previously identified AHDC1 among proteins containing multiple nucleolar localization signals (NoLSs). All four predicted motifs lie within the N-terminal half, at residues 57-78, 385-407, 578-602 and 731-754 (Scott et al. 2010). We also searched for nucleolar detention sequences (NoDS), composite motifs that mediate the condition dependent sequestration and immobilization of proteins within the nucleolus. Canonical NoDSs contain at least one arginine-rich element of the form RR(I/L) and at least two hydrophobic triplets scattered throughout the length of the protein of the form Lh(L/V), where h is a hydrophobic residue (Mekhail et al. 2007; Audas et al. 2012). AHDC1 contains a single RR(I/L) element (RRL, residues 346-348), flanked by two Lh(L/V) triplets (LVV, residues 8-10; LLL, residues 554-556). This arrangement is compatible with the composite organization of NoDSs and suggests a potential mechanism for condition dependent nucleolar retention of AHDC1 (Audas et al. 2012; Jacob et al. 2013). Finally, nucleophosmin (NPM1), a major nucleolar protein, has been shown to interact with proteins containing one or more R-motifs of the form R-X(n)-R, where n is less than or equal to 2. These motifs are frequently, although not invariably, embedded within nucleolar localization signals (Mitrea et al. 2016). We identified 21 nonoverlapping R-motifs in AHDC1, 18 of which occur in the N-terminal half of the protein and only three in the C-terminal half. This asymmetry was never observed in shuffled sequences (z-score > 4, *p* < 0.001).

Thus, several complementary sequence features converge on the possibility that AHDC1 is intrinsically suited for dynamic and context dependent nucleolar association: a high density of charged residues, four predicted NoLSs, the elements of a candidate composite NoDS, and a pronounced enrichment of R-motifs. Notably, all of these features map to the N-terminal half of the protein, which also contains the two AT-hook DNA-binding motifs. These features define a contiguous N-terminal module that combines potential DNA binding with nucleolar targeting signals. This organization suggests that the N-terminal half may be sufficient to direct AHDC1 to the nucleolus and to nucleolus-associated chromatin. The charge-poor C-terminal half, in contrast, may mediate other, predominantly protein-protein, interactions. The modular arrangement is also relevant to Xia-Gibbs syndrome, which is mostly caused by de novo truncating variants (Khayat et al. 2021b). Notably, Khayat and colleagues showed that mid-protein truncations, which preserve the N-terminal half, cause the exogenously expressed mutant protein to accumulate within the nucleolus.

### AHDC1 depletion induces widespread transcriptional remodeling

Although pathogenic variants in *AHDC1* cause Xia-Gibbs syndrome, the transcriptional consequences of *AHDC1* deficiency remain incompletely defined. Because *AHDC1* is broadly expressed across tissues and developmental stages (Bochicchio et al. 2025), we sought to characterize its function in proliferating cells without experimentally induced differentiation. We therefore performed bulk polyA^+^ RNA sequencing in SH-SY5Y cells after 72 hours of transient siRNA-mediated *AHDC1* depletion. To minimize sequence specific off-target effects, two independent siRNAs were used alongside matched non-targeting controls.

Differential expression analysis reveals extensive transcriptional alterations in both experiments (Fig. 2A-B). Using an adjusted *p* value threshold of 0.05, we identify approximately 2,500 differentially expressed genes (DEGs) following depletion with siRNA1 and approximately 6,700 following depletion with siRNA2 (Supplemental Table S2). In both datasets, *AHDC1* is among the most significantly downregulated transcripts (siRNA1: adjusted *p* value = 2.5×10⁻¹¹, log2FC = -0.89; siRNA2: adjusted *p* value = 1.7×10⁻²⁶, log2FC = -0.70), confirming significant depletion at the RNA level. To independently assess the reliability of the RNAseq results, we quantified the expression of a subset of DEGs by RT-qPCR. All the tested genes display changes concordant in direction and broadly comparable in magnitude with the RNAseq estimates, supporting the robustness of the transcriptional profiles (Supplemental Fig. S2).

**Figure 2.**
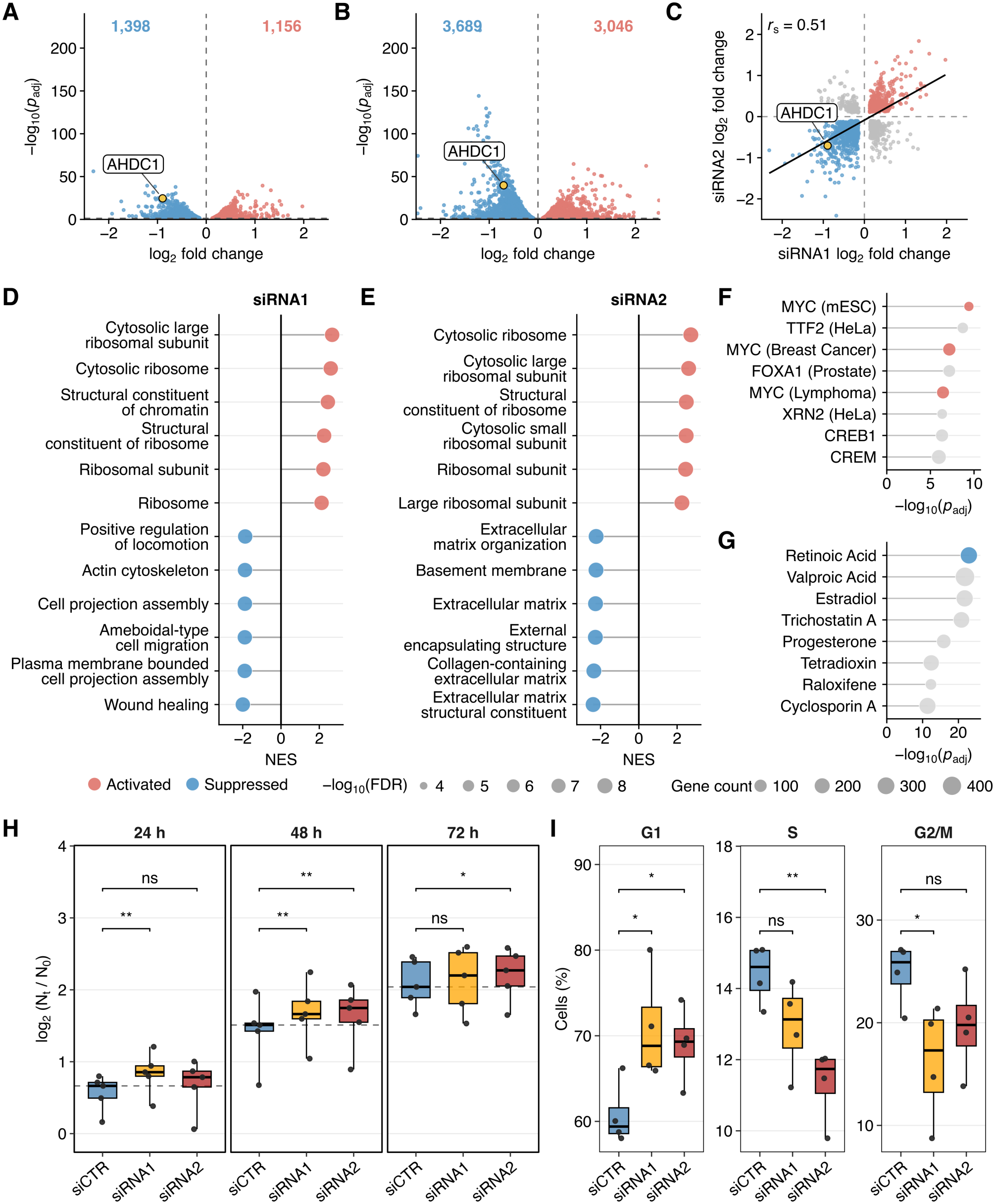
AHDC1 depletion induces widespread transcriptional remodeling and activates growth-associated programs. (A,B) Volcano plots of polyA⁺ RNAseq of SH-SY5Y cells 72 h after transfection with siRNA1 (A; n = 3 per condition) or siRNA2 (B; n = 4 per condition) versus siCTR. Differential expression was tested with DESeq2 (Wald test). Blue and red, significantly down- and upregulated genes (Benjamini–Hochberg-adjusted p < 0.05; horizontal dashed line); numbers give the down- (left) and up- (right) regulated genes. AHDC1 is shown in yellow. (C) Log₂ fold changes with siRNA1 and siRNA2 of genes significant in both comparisons. Red, upregulated by both; blue, downregulated by both; gray, regulated in opposite directions. Black line, least-squares linear fit; rₛ, Spearman’s correlation coefficient. (D,E) Gene set enrichment analysis of Gene Ontology terms (biological process, cellular component and molecular function) for siRNA1 (D) and siRNA2 (E) versus siCTR, with genes ranked by the DESeq2 Wald statistic. The six most significant activated (red) and suppressed (blue) terms are shown; dot size, −log₁₀(FDR); NES, normalized enrichment score. (F,G) Enrichr analysis of genes up- (F; ChEA 2022) and down- (G; DSigDB) regulated by both siRNAs; the eight most significant terms are shown. Colored dots, MYC-related terms (F) and retinoic acid (G); gray dots, other terms; dot size, number of overlapping genes. (H) Proliferation of siCTR-, siRNA1- and siRNA2-transfected cells at 24, 48 and 72 h, measured by trypan blue exclusion and expressed as log₂(Nₜ/N₀), where Nₜ is the number of viable cells at time t and N₀ the number at transfection. Box plots show median and interquartile range; whiskers, minimum to maximum; dots, independent experiments; dashed line, siCTR median. n = 5 independent experiments; two-sided paired t-test versus siCTR. (I) Percentage of cells in G1, S and G2/M phases 72 h after transfection, estimated from integrated nuclear DAPI intensity. Box plots as in H; dots, independent experiments. n = 4; two-sided Welch’s t-test versus siCTR. (ns) *p* > 0.05; (*) *p* < 0.05; (**) *p* < 0.01.

We next evaluated concordance between the two independent siRNA experiments. Despite the difference in the total number of DEGs, genes significantly deregulated in both experiments show concordant directionality, and their fold-change estimates are significantly positively correlated (Fig. 2C; Spearman ρ = 0.51, *p* = 3.47×10⁻¹⁰²). Applying a stringent intersection criterion requiring significance in both datasets (adjusted *p* value < 0.05) and concordant fold-change direction identifies 459 consistently upregulated and 690 consistently downregulated genes (Supplemental Table S3; Fig. 2C). These results demonstrate that *AHDC1* depletion induces extensive and reproducible transcriptional remodeling and indicate that *AHDC1* contributes broadly to the maintenance of cellular transcriptional programs in proliferating cells as well without experimentally induced differentiation.

### *AHDC1* depletion activates growth associated transcriptional programs

To identify biological processes consistently affected by AHDC1 depletion, we performed Gene Set Enrichment Analysis (GSEA) using ranked gene expression changes from both independent siRNA experiments (Subramanian et al. 2005). The enrichment profiles are highly concordant, indicating that the major transcriptional responses are reproducible across the two independent depletion experiments. The most prominent signal in both datasets is the activation of ribosome-related transcriptional programs. Multiple gene sets associated with ribosome biogenesis, ribosomal structure, rRNA processing, and translation are significantly enriched among upregulated genes (Fig. 2D-E). In contrast, gene sets associated with extracellular matrix organization, cell adhesion, and cellular structural components are preferentially enriched among downregulated genes (Fig. 2D-E). This reciprocal pattern suggests a transcriptional shift away from functions associated with differentiated cellular states and toward programs supporting cellular growth and biosynthesis. Consistent with this interpretation, differentiated cells typically invest substantial resources in specialized structural functions, whereas proliferative and progenitor like states are characterized by elevated ribosome biogenesis and protein synthesis (Gingold et al. 2014). Thus, activation of ribosome associated pathways identifies the induction of biosynthetic gene programs as a major transcriptional consequence of *AHDC1* depletion in proliferating SH-SY5Y. We also investigated whether genes affected by *AHDC1* depletion are associated with nucleolar chromatin domains. To this end, we compared the DEGs identified in our RNAseq analyses with previously defined human nucleolar associated domains (hNADs) (Peng et al. 2023). Genes associated with hNADs are enriched among AHDC1 responsive genes, representing approximately 8% of all DEGs compared with 5.5% of all expressed genes in our experiment (*p* = 0.001). This enrichment further links AHDC1 dependent transcriptional changes to genomic compartments functionally associated with the nucleolus and ribosome biogenesis.

Given the prominent activation of ribosome associated programs, we next sought to identify upstream regulatory networks that might contribute to this response. We performed enrichment analyses using the ChIP-X Enrichment Analysis database (ChEA) (Lachmann et al. 2010) and the Drug Signatures Database (DSigDB) (Yoo et al. 2015) on the consensus set of 1,149 genes showing significant and concordant changes in both siRNA experiments. These analyses identify MYC associated signatures as the most significantly enriched category among upregulated genes (Fig. 2F). MYC family transcription factors are established regulators of cellular growth and directly control the expression of ribosomal proteins, ribosome assembly factors, and translation related genes (van Riggelen et al. 2010; Boon et al. 2001). The enrichment of MYC associated signatures is therefore consistent with the activation of a growth related transcriptional program following *AHDC1* depletion. Conversely, retinoic acid (RA) associated signatures comprise the most significantly enriched category among downregulated genes (Fig. 2G). RA signaling is a major regulator of differentiation programs, and *AHDC1* has previously been identified as an RA responsive gene associated with RA dependent transcriptional networks during human stem cell differentiation (Collier et al. 2022). The concurrent enrichment of MYC associated signatures among upregulated genes and RA associated signatures among downregulated genes further supports a coordinated transcriptional shift from differentiation associated pathways toward biosynthetic and growth related programs.

To determine whether this transcriptional shift is accompanied by measurable cellular consequences, we assessed cellular proliferation following *AHDC1* depletion. Cell proliferation was quantified by trypan blue exclusion assay performed using five biological replicates for each siRNA and control condition. Cell numbers were measured at 0, 24, 48, and 72 hours after transfection, and growth was expressed as the logarithm of the ratio between the cell count at each time point and the corresponding count at time 0. Both *AHDC1* targeting siRNAs show a consistent trend toward increased population growth relative to control cells without significant changes in cell death. This effect reaches statistical significance at 48 hours for both independent siRNAs (siRNA1 *p* = 0.005; siRNA2 *p* = 0.008; Fig. 2H), indicating that AHDC1 depletion is associated with increased expansion of the SH-SY5Y cell population.

We next asked whether this increase in proliferation is accompanied by changes in cell-cycle distribution. To this end, we estimated the proportion of cells in each cell-cycle phase from the integrated nuclear DAPI fluorescence intensity measured in confocal images of siCTR-, siRNA1- and siRNA2-transfected cells, following the approach described by Roukos and colleagues (Roukos et al. 2015). With both independent siRNAs, *AHDC1* depletion significantly increases the fraction of cells assigned to G1, with a corresponding reduction in the fractions assigned to S and/or G2/M (siRNA1 *p* = 0.04; siRNA2 *p* = 0.03; Fig. 2I). These results suggest that *AHDC1* depletion might alter cell-cycle distribution. However, classification based on DNA content alone cannot establish which phase changes in duration. Given the increased population growth, the larger G1 fraction is unlikely to reflect a block in G1. A more plausible interpretation is that cells progress faster through S and/or G2/M, which would increase the relative fraction of cells observed in G1. Direct measurements of phase duration, for example by live-cell imaging with cell-cycle reporters or EdU pulse-chase labeling, will be required to distinguish this possibility from changes in G1 duration, cell-cycle entry or cell survival.

### MYC family expression changes do not fully account for transcriptional activation of ribosomal protein genes

To determine whether changes in MYC family expression could account for the observed induction of ribosome related programs, we examined the expression of MYC family members in the SH-SY5Y dataset. *MYC* and *MYCL* transcript levels do not change significantly following *AHDC1* depletion, whereas *MYCN* is significantly upregulated. Despite this increase, *MYCN* expression remains approximately one order of magnitude lower than *MYC* expression. These observations are compatible with a possible contribution of *MYCN* to the transcriptional response but do not establish that MYC family transcriptional deregulation alone accounts for the robust activation of ribosome related transcriptional programs following *AHDC1* depletion.

To further investigate the relationship between MYC family expression and ribosomal gene activation in an independent and transcriptionally dynamic context, we reanalyzed the publicly available bulk RNA sequencing dataset generated from hESCs carrying *AHDC1* mutations and undergoing differentiation induced by RA and BMP4 (Collier et al. 2022). This dataset includes wildtype and *AHDC1* mutant cells sampled at four stages: undifferentiated hESCs, day 7 progenitors, day 50 cells, and induced keratinocytes. Differential expression analysis reveals widespread transcriptional alterations at all four stages, with the number of differentially expressed genes increasing at later time points (Supplemental Table S4; Fig. 3A-D). These results indicate that *AHDC1* mutation is associated with persistent and progressively more extensive transcriptional dysregulation during differentiation.

**Figure 3.**
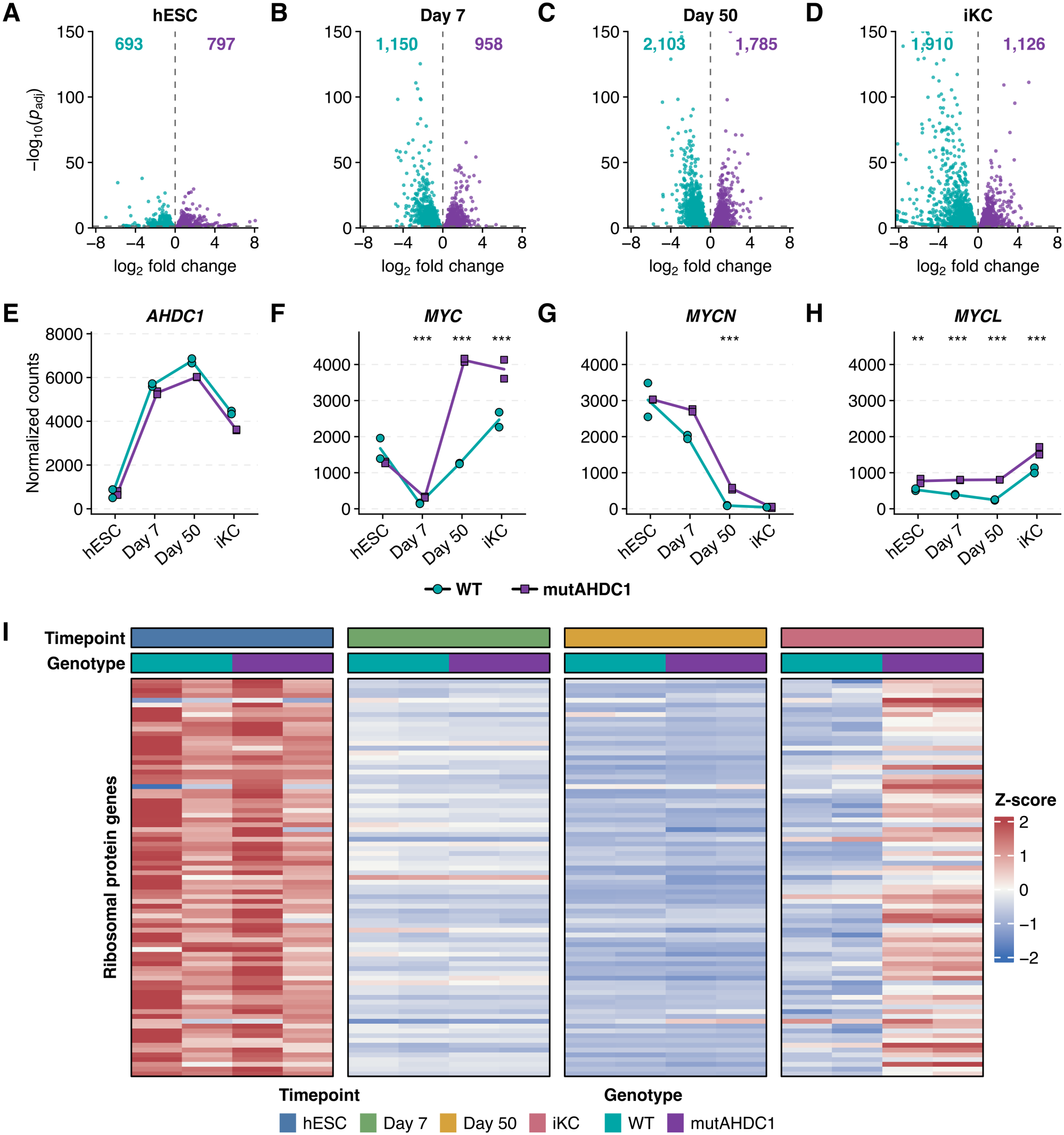
Reanalysis of the differentiation time-course dataset generated by Collier et al. (2022). (A–D) Volcano plots of RNAseq of AHDC1-mutant (mutAHDC1) versus wildtype (WT) cells at four stages: undifferentiated hESCs (A), day 7 progenitors (B), day 50 cells (C) and induced keratinocytes (iKC; D). n = 2 per genotype and stage. Differential expression was tested with DESeq2 (Wald test). Teal and purple, genes significantly downregulated and upregulated in mutAHDC1 (Benjamini–Hochberg-adjusted p < 0.05; horizontal dashed line); numbers give the down- (left) and up- (right) regulated genes. Log₂ fold changes beyond ±8 are drawn at the axis limit. (E–H) DESeq2-normalized counts of *AHDC1* (E), *MYC* (F), *MYCN* (G) and *MYCL* (H) expression across differentiation in WT (teal circles) and mutAHDC1 (purple squares) cells. Symbols, individual replicates; lines, mean. Asterisks, DESeq2 adjusted *p* of mutAHDC1 versus WT at each stage: (**) *p* < 0.01; (***) *p* < 0.001. (I) Expression of ribosomal protein coding genes in each sample, grouped by stage and genotype, shown as row Z-scores of log₂-transformed normalized counts.

We first evaluated *AHDC1* expression across the differentiation time-course. No significant differences in *AHDC1* transcript abundance are detected between wildtype and mutant cells at any stage (Fig. 3E; adjusted *p* value > 0.05 for all comparisons). This observation is consistent with the *AHDC1* mutant transcripts remaining stable rather than undergoing substantial nonsense mediated decay. It also indicates that the observed transcriptional alterations are unlikely to result from reduced *AHDC1* mRNA abundance and are instead consistent with functional impairment at the protein level.

We next examined MYC family gene expression. In *AHDC1* mutant cells, *MYC* expression is comparable to that of wildtype cells in undifferentiated hESCs but becomes significantly higher in day 7 progenitors, then shows the strongest increase compared with wildtype cells at day 50 and remains elevated in induced keratinocytes (Fig. 3F). In contrast, *MYCN* shows a significant but transient increase only at day 50 and remains otherwise largely comparable between genotypes (Fig. 3G). Finally, *MYCL* expression is significantly higher at all stages (Fig. 3H). We then asked whether increased MYC family expression is accompanied by transcriptional activation of its canonical downstream targets involved in ribosome biogenesis. During normal differentiation, ribosomal protein gene expression undergoes progressive repression, consistent with the reduction in biosynthetic activity associated with lineage commitment (Chau et al. 2018). Notably, despite the significant increase in the expression of all MYC family members, which is greatest at day 50, ribosomal protein gene expression remains broadly comparable between *AHDC1* mutant and wildtype cells at this time point (Fig. 3I). In contrast, marked activation of the ribosomal protein gene program emerges only at the induced keratinocyte stage, where 65 of the 87 quantified ribosomal protein coding genes are significantly upregulated in *AHDC1* mutant cells (Fig. 3I). This temporal dissociation between MYC upregulation and ribosomal protein gene activation argues against a simple model in which increased expression of MYC family transcription factors directly determines the transcriptional phenotype associated with *AHDC1* deficiency. Although MYC family deregulation may contribute to the observed responses, elevated transcript abundance of MYC family members alone is not sufficient to account for ribosomal protein gene activation, as demonstrated by the absence of this response at day 50 despite significantly increased expression of all the members of the MYC family. These findings indicate that additional regulatory and possibly post-translational changes are required to enable the activation of growth associated transcriptional programs following *AHDC1* deficiency.

### Transcriptional responses to AHDC1 depletion are associated with pre-existing promoter chromatin states

Given the activation of growth-associated transcriptional programs following *AHDC1* depletion, we next sought to determine whether these changes are accompanied by alterations in DNA methylation. Previous work by Collier and colleagues reported increased DNA methylation at CpG islands during RA/BMP4 induced differentiation of *AHDC1* mutant cells (Collier et al. 2022). Because CpG islands are key regulatory elements whose methylation status can influence promoter activity and long-term gene expression states (Deaton and Bird 2011), we investigated whether changes in DNA methylation could account for the transcriptional alterations observed following *AHDC1* depletion in our cellular model. To address this question, we analyzed genome wide DNA methylation profiles generated using the Illumina EPIC array from SH-SY5Y cells following depletion with the two independent *AHDC1* targeting siRNAs. Differential methylation analysis does not identify any probe passing the significance threshold in either experiment (Supplemental Fig. S3; Supplemental Table S5). Thus, the extensive transcriptional response induced by AHDC1 depletion occurs in the absence of detectable changes in CpG DNA methylation in proliferating SH-SY5Y cells. Together with the rapid onset of the transcriptional phenotype, these findings indicate that changes in DNA methylation are unlikely to represent the primary mechanism mediating the transcriptional effects of *AHDC1* depletion in this experimental context.

We next asked whether genes responding to *AHDC1* depletion are nevertheless associated with distinct pre-existing promoter methylation states. We examined methylation levels of EPIC probes overlapping promoter regions, defined as -1,500 to +500 bp relative to the transcription start site, for protein coding genes classified as upregulated or downregulated relative to the overall background of expressed genes in the silencing RNAseq experiments. Promoters of genes downregulated following *AHDC1* depletion show significantly higher methylation levels than those of upregulated genes and the expressed gene background consistently across all three sample types (Fig. 4A; *p* = 0.007, 0.001 and 0.016 for siCTR, siRNA1 and siRNA2, respectively). Thus, although *AHDC1* depletion does not induce detectable changes in DNA methylation, the pre-existing methylation state of promoters appears to be associated with the direction of the transcriptional response.

**Figure 4.**
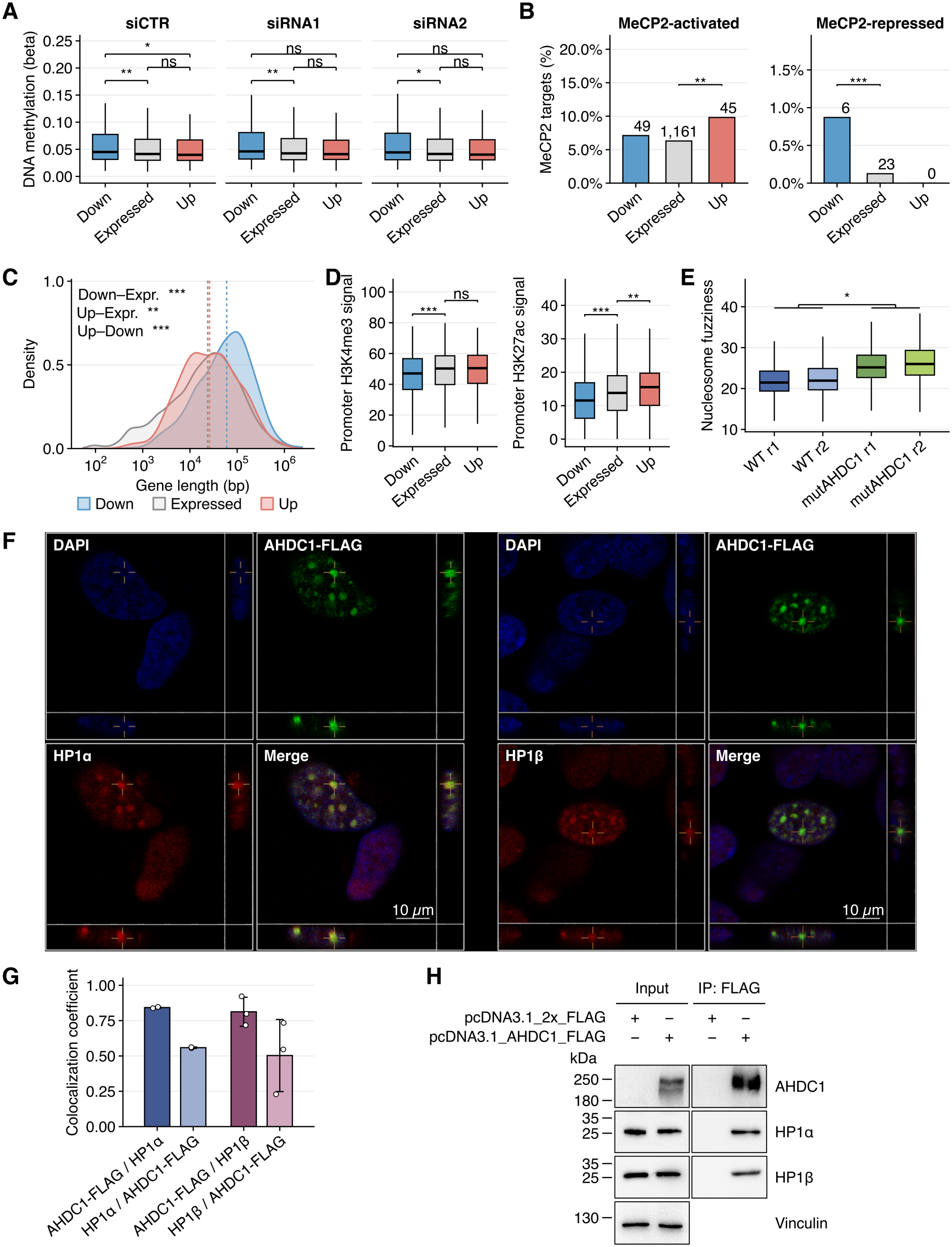
Chromatin features of AHDC1-responsive genes and association of AHDC1 with HP1 proteins. (A) DNA methylation (β value) at the promoters of three groups of protein coding genes: downregulated (Down; n = 679) or upregulated (Up; n = 405) by both siRNAs, and the other expressed genes (Expressed; n = 11,417). Methylation is shown in siCTR, siRNA1 and siRNA2 cells (mean of three replicates). For each gene, the CpG closest to the transcription start site within −1,500/+500 bp was used. Two-sided pairwise Wilcoxon rank-sum test within each condition. (B) Percentage of MeCP2-activated (left) and MeCP2-repressed (right) genes (Liu et al. 2024) among Down, Expressed and Up genes; numbers above the bars give the MeCP2 targets in each group. Two-proportion test of Up versus Expressed (MeCP2-activated) and of Down versus Expressed (MeCP2-repressed). (C) Gene length distributions of Down (n = 689), Expressed (n = 18,561) and Up (n = 455) genes; dashed lines, medians. Two-sided Wilcoxon rank-sum test. (D) Promoter H3K4me3 (left) and H3K27ac (right) ChIPseq signal for the same protein coding gene groups in proliferating SH-SY5Y cells (Sengupta et al. 2022). Two-sided Wilcoxon rank-sum test versus Expressed. (E) Promoter nucleosome fuzziness in WT and mutAHDC1 cells at day 7 of differentiation (two replicates each; ATACseq data from Collier et al. 2022). Welch’s t-test on the replicate medians. Box plots in A, D and E show median and interquartile range; whiskers, 1.5 × interquartile range; outliers are not shown. (F) Confocal images of SH-SY5Y cells transfected with AHDC1-FLAG, stained for FLAG and HP1α (left) or HP1β (right), with DAPI. Orthogonal views of the z-stack are shown below and to the right of each image. Scale bars, 10 µm. (G) Colocalization coefficients between AHDC1-FLAG and HP1α or HP1β. Bars, mean ± SD; dots, individual measurements. (H) FLAG co-immunoprecipitation from SH-SY5Y cells transfected with pcDNA3.1-AHDC1-FLAG or the empty pcDNA3.1-2×FLAG vector. Input and FLAG immunoprecipitate (IP) were immunoblotted for AHDC1, HP1α, HP1β and vinculin. Molecular weight markers in kDa. (ns) *p* > 0.05; (*) *p* < 0.05; (**) *p* < 0.01; (***) *p* < 0.001.

This relationship prompted us to examine methyl-CpG binding protein 2 (MeCP2), a broadly acting chromatin regulator that binds methylated DNA to help regulate gene transcription, particularly in the central nervous system. Its activity is therefore strongly influenced by the DNA methylation context. MeCP2 binds broadly across the genome and was initially described primarily as a transcriptional repressor (Nan et al. 1997). Its regulatory activity is now recognized as considerably more complex and context dependent, with recent evidence indicating that MeCP2 broadly supports positive transcriptional regulation in neural cells (Liu et al. 2024). MeCP2 dependent regulation is influenced by both chromatin and DNA methylation context, and MeCP2 has also been associated with preferential repression of the transcription of long neuronal genes (Sugino et al. 2014; Gabel et al. 2015; Boxer et al. 2020). We therefore tested the overlap between AHDC1 responsive genes in SH-SY5Y cells and genes reported by Liu et al. to be bound and positively or negatively regulated by MeCP2 in differentiated neurons (Liu et al. 2024). Relative to the background of expressed genes, downregulated genes following AHDC1 depletion are enriched among MeCP2 repressed genes (*p* = 9.03×10^-06^; Fig. 4B), whereas genes upregulated following AHDC1 depletion are enriched among MeCP2 activated genes (*p* = 0.003; Fig. 4B). We further examined gene lengths and found that genes downregulated following AHDC1 depletion are significantly longer than both upregulated genes and the background of expressed genes (Fig. 4C; median length 60.0 kb vs. 26.0 kb and 23.8 kb, respectively; p < 2.2 × 10⁻¹⁶). Together with their higher promoter methylation levels, these features are consistent with known relationships between MeCP2 activity, DNA methylation and gene length in neural contexts (Sugino et al. 2014; Gabel et al. 2015; Boxer et al. 2020) and identify the broad MeCP2 associated regulation as an additional transcriptional program coherently represented among *AHDC1* responsive genes.

We then investigated whether the transcriptional response to *AHDC1* depletion is more generally associated with the pre-existing chromatin state of responsive promoters. Using histone modification profiles generated in proliferating wildtype SH-SY5Y cells (Sengupta et al. 2022), we found that promoters of genes downregulated following *AHDC1* depletion show significantly lower levels of the active chromatin marks H3K4me3 and H3K27ac than promoters of upregulated genes and the background expressed genes (H3K4me3 *p* = 1.80×10^-5^, H3K27ac *p* = 1.63×10^-10^; Fig. 4D). Conversely, promoters of upregulated genes show significantly higher H3K27ac signal (*p* = 0.003; Fig. 4D). These observations further indicate that the direction of the transcriptional response to *AHDC1* depletion is associated with the regulatory state of the affected *loci* before depletion.

So far, our findings are consistent with a model in which AHDC1 may restrict access to chromatin, thereby constraining or shaping transcriptional output according to the underlying epigenetic state and chromatin plasticity. We therefore asked whether *AHDC1* mutations might also be associated with changes in nucleosome organization at gene promoters. We reanalyzed the ATACseq dataset generated by Collier et al. and quantified nucleosome-positioning fuzziness at gene promoters which provides an indication of the precision of nucleosome positioning across the cell population. The original study generated ATACseq profiles from day 7 differentiating cells, including two wildtype and two *AHDC1* mutant biological replicates. Promoters in *AHDC1* mutant cells show significantly increased nucleosome fuzziness compared with wildtype cells (*p* = 0.028; Fig. 4E), suggesting less precise nucleosome positioning or more heterogeneous nucleosome occupancy across the cell population. Increased fuzziness does not by itself demonstrate greater chromatin accessibility. However, it is consistent with less positionally constrained nucleosome occupancy that could increase the opportunity for regulatory factors to engage chromatin.

Together, these analyses indicate that the transcriptional consequences of *AHDC1* perturbation are associated with the chromatin context of responsive *loci*. Promoter DNA methylation, active histone marks, gene length, MeCP2 associated regulatory programs, and altered nucleosome positioning converge on a model in which the regulatory state of the genome influences its response to *AHDC1* loss. Combined with the MYC associated signatures described above, these findings are consistent with the possibility that AHDC1 normally constrains the opportunity for broadly acting regulatory factors to engage chromatin. Although our data do not directly demonstrate increased MYC or MeCP2 occupancy following *AHDC1* depletion, they support a model in which loss of *AHDC1* increases regulatory access to permissive genomic regions, potentially through changes in nuclear or chromatin crowding favoring access to opportunistic and broadly acting regulatory factors such as MYC and MeCP2.

### AHDC1 associates with HP1α and HP1β in the nucleus

To explore possible mechanisms underlying the transcriptional effects of AHDC1 depletion, we first surveyed protein-protein interaction resources for proteins potentially associated with AHDC1. Querying the BioGRID (Oughtred et al. 2021) and IntAct (Del Toro et al. 2022) databases in 2022 retrieved 68 and 22 putative AHDC1 interactors, respectively (Supplemental Table S6). Functional network reconstruction using STRING reveals a strong enrichment for proteins involved in chromatin organization, histone biology, and DNA related processes. Notable candidates include members of the CBX family, including CBX1, CBX3, CBX5, and CBX6, histone proteins, and several factors implicated in neurodevelopmental disorders, including ADNP, CHAMP1, and MYH9. Notably, FBL was also identified among the potential AHDC1 interactors. Among these candidates, CBX1 (HP1β) and CBX5 (HP1α) were the best supported interactors, with the largest number of supporting references. Both were independently identified in BioGRID and IntAct and are established regulators of heterochromatin organization and transcriptional control. Inspecting the AHDC1 amino acid sequence, we identified two candidate HP1 binding motifs conforming to the canonical PXVXL consensus, PVVQL at residues 120-124 and PNVIL at residues 1139-1143 (Fig. 1F), providing a potential sequence basis for the association between AHDC1 and HP1 proteins.

To experimentally investigate this relationship, we performed colocalization analyses in SH-SY5Y cells transiently expressing AHDC1-FLAG (immunoprecipitation of endogenous AHDC1 proved technically challenging). In agreement with the distribution of endogenous AHDC1, AHDC1-FLAG localizes predominantly to the nucleus and forms discrete nucleoplasmic *puncta*, including regions adjacent to DAPI poor areas consistent with nucleolar localization (Fig. 4F). HP1α and HP1β show the expected nuclear distribution and extensive spatial overlap with AHDC1-FLAG. Quantitative analysis indicates that approximately 80% of the AHDC1-FLAG positive signal overlaps with either HP1α or HP1β, whereas approximately 50% of the HP1 positive signal overlaps with AHDC1-FLAG (Fig. 4G). We next asked whether this spatial association is also detectable biochemically. Transient expression of AHDC1-FLAG enabled efficient affinity purification using anti-FLAG resin. Under these conditions, both HP1α and HP1β specifically co-immunoprecipitate with AHDC1-FLAG (Fig. 4H). Together with the colocalization data and the presence of candidate HP1 binding motifs in AHDC1, these results provide convergent evidence that AHDC1 associates with HP1α and HP1β in the nucleus.

### AHDC1 depletion does not detectably alter HP1α and HP1β chromatin occupancy in proliferating SH-SY5Y cells

Given the association between AHDC1 and the heterochromatin proteins HP1α and HP1β, we next investigated whether *AHDC1* depletion affects their genomic distribution. We performed ChIPseq for HP1α (CBX5) and HP1β (CBX1) in SH-SY5Y cells following *AHDC1* depletion using a pool of the two siRNAs in biological duplicate. Matched scrambled non-targeting siRNA treated cells were used as controls, and corresponding Input chromatin samples were collected for all experiments. Sequencing achieved a high average genomic coverage of approximately 30×, and reads were aligned to the T2T-CHM13 human reference genome retaining a single alignment for multimapping reads to enable coverage estimation also in repetitive and heterochromatin rich regions.

As an initial quality assessment, we examined the physical and genomic properties of the immunoprecipitated chromatin. Compared with Input libraries, both CBX1 and CBX5 ChIP libraries display significantly longer fragment sizes, with median insert sizes of 267 bp and 268 bp, respectively, compared with 225 bp for Input libraries (*p* < 2.2 × 10⁻¹⁶; Fig. 5A). This pattern is consistent with enrichment for compact chromatin domains representing preferential HP1 associated regions and known to display increased resistance to sonication (Teytelman et al. 2009; Meyer and Liu 2014). We next assessed the genomic composition of HP1 bound chromatin using RepeatMasker annotations. For each sample, we quantified ChIP coverage within RepeatMasker annotated regions and calculated enrichment relative to the corresponding Input library as ChIP enrichment over Input (EOI). Both CBX1 and CBX5 ChIP samples show strong enrichment over SAR satellite repeats, which in the T2T-CHM13 annotation correspond predominantly to HSat1A pericentromeric satellites (Supplemental Fig. S4). This distribution is consistent with the established localization of HP1α and HP1β within constitutive heterochromatin, where they contribute to chromosome organization and stability (Bannister et al. 2001; Cheutin et al. 2003; Maison and Almouzni 2004). Additional enrichment is observed over AT rich simple repetitive elements, whereas GC rich repeat classes are predominantly depleted. These patterns are consistent with the composition of constitutive heterochromatin and further support the specificity of the immunoprecipitation (Saksouk et al. 2015; Becker et al. 2017). Importantly, the overall EOI profiles are highly similar between control and AHDC1 depleted cells. In both conditions, SAR satellites remain among the repeat classes showing the strongest HP1 enrichments, indicating that the canonical pericentromeric HP1 associated signature is preserved following *AHDC1* depletion. Several additional repeat classes reach higher levels of statistical significance after *AHDC1* depletion, potentially reflecting reduced variability of the HP1 signal in AHDC1 depleted cells, although no repeat class shows significant differential EOI between control and AHDC1 depleted samples for either HP1 isoform. Finally, analysis of ChIP EOI across windows corresponding to Giemsa stained chromosome bands shows preferential HP1 enrichment in Giemsa positive bands, whereas Giemsa negative bands display predominantly depleted HP1 signal (Fig. 5B). This distribution is consistent with the established preferential association of HP1 proteins with compact, heterochromatin rich genomic regions.

**Figure 5.**
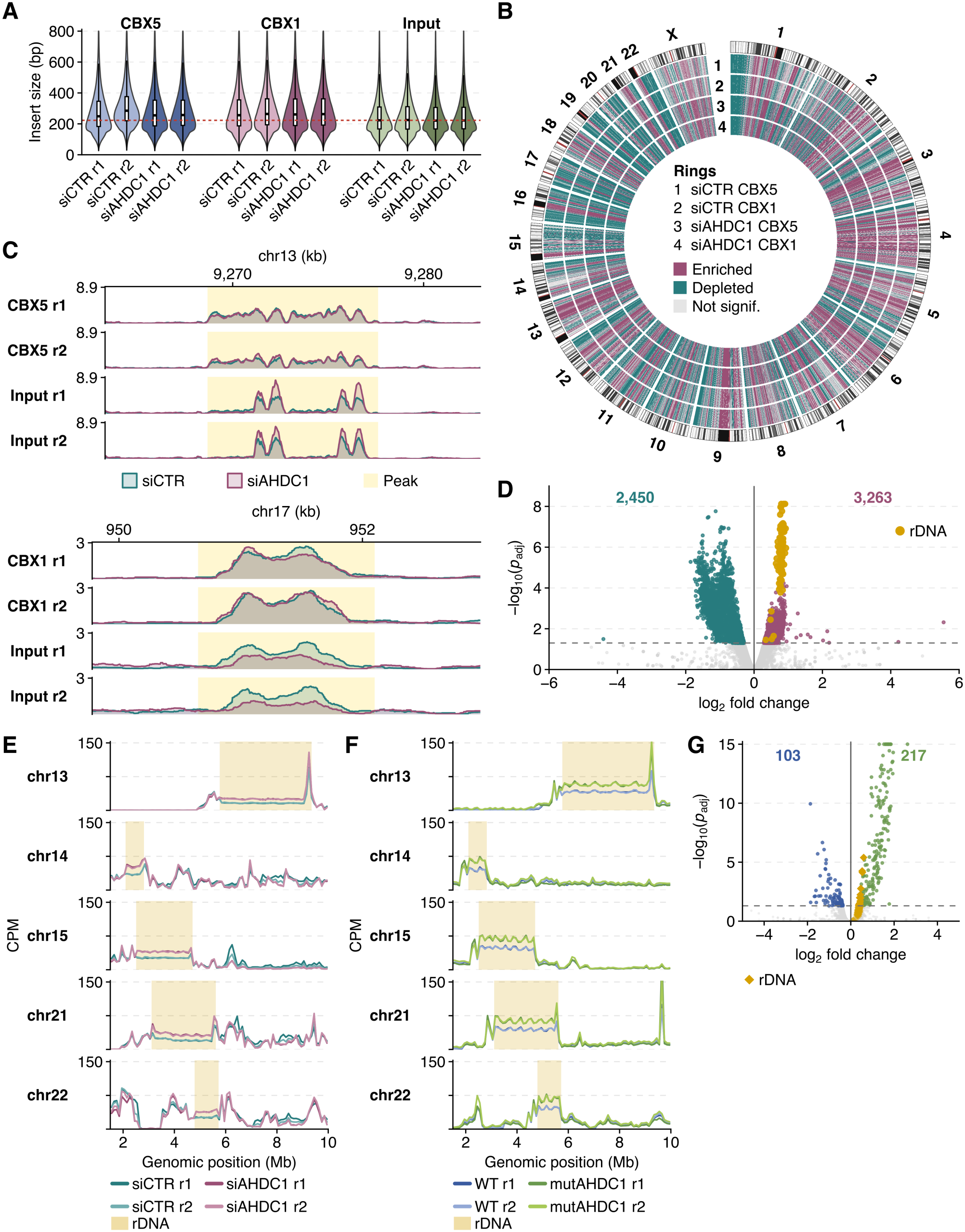
AHDC1 depletion alters chromatin-associated signals without detectable redistribution of HP1 proteins. (A) Insert-size distributions in CBX5 (HP1α), CBX1 (HP1β) and Input libraries from siCTR and siAHDC1 SH-SY5Y cells (two replicates each; siAHDC1, siRNA1 and siRNA2 combined). Violins with box plots (median and interquartile range); red dashed line, mean of the Input medians. (B) Genome-wide CBX5 and CBX1 enrichment over Input in non-overlapping 100-kb windows of the T2T-CHM13v2.0 autosomes and X chromosome. Rings, from outside: 1, siCTR CBX5; 2, siCTR CBX1; 3, siAHDC1 CBX5; 4, siAHDC1 CBX1. Plum and teal, windows significantly enriched or depleted relative to Input (DESeq2, Wald test, Benjamini–Hochberg-adjusted *p* < 0.001); gray, not significant. The outer track is the cytoband ideogram, showing Giemsa-positive and Giemsa-negative bands. (C) CBX5 (chr13, top) and CBX1 (chr17, bottom) ChIPseq and Input signal in siCTR (teal) and siAHDC1 (plum) cells at two peaks identified as significantly differential by Input-corrected DiffBind analysis (shaded). (D) Differential coverage of Input libraries in 100-kb windows, siAHDC1 versus siCTR. Coverage was tested with DESeq2 (Wald test). Teal and plum, windows with significantly reduced or increased coverage (Benjamini–Hochberg-adjusted *p* < 0.05; dashed line); numbers give the windows in each direction. Yellow, significant windows overlapping rDNA arrays. (E,F) Input (E; siCTR and siAHDC1) and ATACseq (F; WT and mutAHDC1 cells at day 7, Collier et al. 2022) signal in 100-kb windows along the short arms of the acrocentric chromosomes. Signal is shown in counts per million (CPM) for each replicate; shaded areas, rDNA arrays. (G) Differential ATACseq coverage in 100-kb windows, mutAHDC1 versus WT in differentiating hESCs at day 7 (n = 2 per genotype). Coverage was tested with DESeq2 (Wald test). Blue and green, windows with significantly reduced or increased accessibility (Benjamini–Hochberg-adjusted *p* < 0.05; dashed line); numbers give the windows in each direction. Yellow diamonds, windows overlapping rDNA arrays.

We then performed canonical peak based differential binding analysis using MACS3 and DiffBind, incorporating the corresponding Input libraries to identify genomic regions showing differential HP1 occupancy between conditions after correction for the Input signal (Zhang et al. 2008; Wu et al. 2015). This analysis identifies only 25 peaks classified as significantly differentially bound between control and AHDC1 depleted cells (Supplemental Fig. S5). However, manual inspection of these regions in the genome browser reveals highly similar HP1α and HP1β ChIP profiles between conditions, whereas the corresponding Input libraries show clear differences in the coverage. The apparent differential binding therefore seems to be primarily driven by variation in the Input signal rather than by redistribution of HP1 proteins (Fig. 5C). Although Input libraries are primarily used as background controls, their genome wide coverage is inherently nonuniform and is influenced by chromatin fragmentation efficiency and properties of the underlying genomic regions, including chromatin compaction, GC content, replication timing and library preparation biases (Chen et al. 2012; Teytelman et al. 2009; Meyer and Liu 2014). In particular, chromatin compaction can influence fragmentation efficiency, with compact domains tending to yield lower representation than more accessible regions (Auerbach et al. 2009; Teytelman et al. 2009). Differences in Input coverage can therefore contain information related to underlying chromatin properties, particularly following perturbation of a factor with potential chromatin associated functions such as AHDC1. Consistent with this interpretation, repeating the differential binding analysis without Input subtraction fails to identify significant differences between control and AHDC1 depleted samples for either HP1 isoform (Supplemental Fig. S6).

These analyses demonstrate that the ChIPseq experiments recover the expected genomic features of HP1 associated heterochromatin and provide no evidence for detectable redistribution of HP1α or HP1β following *AHDC1* depletion in proliferating SH-SY5Y cells. Instead, the analyses identify reproducible differences in the underlying Input chromatin, prompting us to investigate whether these changes reflect alterations in specific genomic compartments.

### AHDC1 perturbation is associated with increased rDNA chromatin accessibility

Because the apparent differential signal in the HP1 ChIPseq analysis is primarily driven by differences in the corresponding Input libraries, we next examined the genomic distribution of the Input signal. We performed differential coverage analysis across 100 kb genomic windows by comparing read coverage between (1) Input siAHDC1 versus Input siCTR, (2) CBX5 ChIP siAHDC1 versus CBX5 ChIP siCTR, and (3) CBX1 ChIP siAHDC1 versus CBX1 ChIP siCTR samples. Input libraries show widespread differences between conditions, with approximately 5,700 windows displaying significantly altered coverage following AHDC1 depletion (3,263 increased and 2,450 reduced; Fig. 5D). Because Input coverage might be influenced by local chromatin properties and fragmentation efficiency, these differences are consistent with alterations in the underlying chromatin organization following AHDC1 depletion. In contrast, the same analysis applied directly to CBX5 and CBX1 ChIP samples does not identify significant differences between conditions consistent with the peak analysis (Supplemental Fig. S7A-B). Inspection of the genomic distribution of the altered Input windows reveals that regions containing ribosomal DNA clusters are the most strongly affected *loci* following *AHDC1* depletion (Fig. 5D-E). All analyzed windows overlapping rDNA clusters on the acrocentric chromosomes show significantly increased Input coverage after *AHDC1* depletion. These observations indicate that *AHDC1* depletion strongly affects the chromatin associated background signal at rDNA regions within the nucleolar compartment. We additionally quantified coverage across gene bodies using the annotated start and end coordinates of individual genes. Interestingly, Input coverage across ribosomal protein coding genes is significantly higher in AHDC1 depleted samples than in controls, whereas the corresponding distributions in CBX1 and CBX5 ChIP samples do not differ between conditions (Supplemental Fig. S7C). Thus, changes in Input representation extend beyond rDNA loci to protein coding genes involved in ribosome biogenesis, further linking AHDC1 depletion to chromatin associated changes at ribosome related genomic compartments. To assess whether the rDNA coverage differences reflect altered rRNA transcription, we quantified the 5’ ETS region of the pre-rRNA by RT-qPCR at 48 and 72 hours post silencing. 5’ ETS levels are increased in cells treated with siRNA1 but remain unchanged in cells treated with siRNA2 (Supplemental Fig. S8). Given this discordance between the two siRNAs, our data do not allow us to conclude that *AHDC1* depletion alters rRNA transcription. Direct measurement of nascent transcription at the rDNA, for example by metabolic labeling of newly synthesized RNA or by RNA Pol I occupancy, will be required to address this point.

To determine whether the increased rDNA associated signal observed in SH-SY5Y Input libraries might correspond to altered chromatin accessibility in an independent system, we reanalyzed the ATACseq dataset generated by Collier and colleagues (Collier et al. 2022). We first performed genome wide differential coverage analysis across 100 kb windows. This analysis identifies a limited number of significantly altered intervals, with a predominance of increased coverage in *AHDC1* mutant cells (Fig. 5G). Notably, several of the most significantly altered windows overlap annotated rDNA regions on the acrocentric chromosomes, independently identifying rDNA containing loci as prominent genomic compartments affected by *AHDC1* deficiency. We next examined accessibility specifically across annotated rDNA intervals. Across all five acrocentric chromosomes, *AHDC1* mutant cells show increased ATACseq coverage over rDNA containing windows compared with wildtype controls (Fig. 5F). The average coverage increases from 45.14 CPM in wildtype cells to 64.18 CPM in *AHDC1* mutant cells, corresponding to a mean difference of approximately 20 CPM (*p* < 2.2×10⁻¹⁶). Thus, the increased rDNA coverage initially detected in SH-SY5Y Input libraries is complemented by increased ATACseq signal at rDNA loci in differentiating AHDC1 mutant cells, consistent with increased chromatin accessibility in this independent model.

These independent datasets associate *AHDC1* perturbation with altered chromatin properties at rDNA loci. Combined with the transcriptional activation of ribosome associated gene programs observed following *AHDC1* depletion, these findings identify rDNA chromatin and nucleolar organization as prominent components of the cellular response to *AHDC1* perturbation.

### Transcriptional activation of biosynthetic programs is uncoupled from protein synthesis

To determine whether the transcriptional activation of ribosome biogenesis programs is accompanied by increased protein output, we measured global protein synthesis using the SUnSET assay at 48 hours after silencing, when the increase in proliferation was most significant. *AHDC1* depletion results in a modest but concordant reduction in puromycin incorporation with both independent siRNAs (Fig. 6A). This decrease is significant for siRNA1 and siRNA2, indicating that activation of ribosome associated transcriptional programs is not accompanied by increased global translation.

**Figure 6.**
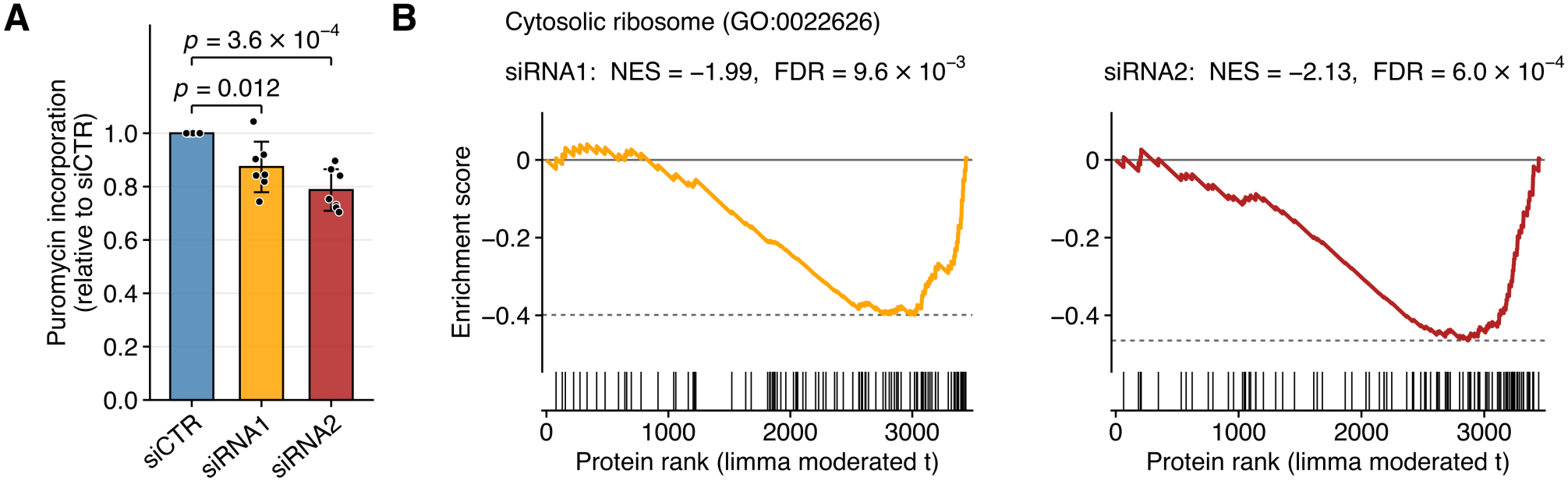
Transcriptional activation of biosynthetic programs is uncoupled from protein synthesis. (A) Global protein synthesis measured by SUnSET in SH-SY5Y cells 48 h after transfection with siCTR, siRNA1 or siRNA2. Puromycin signal was normalized to total protein (Ponceau staining) and then to siCTR within each experiment. Bars, mean ± SD; dots, independent experiments (n = 7). *p*, two-sided paired t-test versus siCTR. (B) Running enrichment score of the Gene Ontology term cytosolic ribosome (GO:0022626) in the SH-SY5Y proteome (LC-MS/MS; n = 4 per condition) after transfection with siRNA1 (left) or siRNA2 (right). Proteins are ranked by the limma moderated t-statistic versus siCTR. Black ticks mark the proteins of the gene set; dashed line, maximum deviation of the enrichment score. NES and FDR from gene set enrichment analysis are given above each plot.

We also performed quantitative proteomic profiling 72 hours after silencing, using four biological replicates for each siRNA and matched controls, to determine which transcriptional changes were reflected in protein abundance. Differential protein abundance analysis does not identify individual proteins passing significance thresholds after multiple testing correction (Supplemental Table S7). We therefore asked whether coordinated changes could be detected at the pathway level by applying ranked Gene Set Enrichment Analysis to the global quantitative proteomic results. This approach can identify modest but coordinated alterations across functionally related groups of genes/proteins that may not emerge from analyses of individual genes/proteins (Subramanian et al. 2005). Unexpectedly, the only significantly enriched functional terms shared between the two siRNAs are related to cytoplasmic translation, ribosomes, and cell adhesion, all displaying negative enrichment scores. In Figure 6B we report the enrichment plots for the cytosolic ribosomal class showing significant negative enrichment with both siRNAs (Fig. 6B). These scores indicate a coordinated reduction in the abundance of proteins associated with these functional categories following *AHDC1* depletion. Such a proteomic pattern is consistent with the modest but significant reduction in global protein synthesis already detected at 48 hours by the SUnSET assay.

These results reveal an uncoupling between the transcriptional and protein level responses to AHDC1 depletion. Despite the transcriptional activation of ribosome biogenesis and ribosomal protein gene programs, global protein synthesis decreases, albeit modestly, and proteins associated with ribosome biogenesis show a coordinated reduction in abundance.

## DISCUSSION

Our findings indicate that AHDC1 activity impacts transcriptional regulation, translation and chromatin organization across cellular models and show that AHDC1 is preferentially enriched in perinucleolar regions. In proliferating SH-SY5Y cells, AHDC1 depletion promotes ribosome biogenesis and MYC associated transcriptional programs, alongside increased population growth, altered cell-cycle distribution, reduced protein synthesis and smaller nuclei. In parallel, increased coverage over rDNA regions in ChIPseq Input libraries and increased ATACseq signal in AHDC1 mutant differentiating hESCs identify rDNA chromatin and the nucleolus as a recurrent target of the response to *AHDC1* perturbation. Together, these findings suggest that AHDC1 contributes to cellular regulation beyond its previously described role during differentiation, which may help explain its widespread expression across cell types and tissues throughout life (Bochicchio et al. 2025).

The connection with the nucleolus is supported by AHDC1 sequence features, candidate protein interactions and subnuclear localization. Predicted nucleolar localization signals, candidate nucleolar detention sequences and arginine-rich motifs are concentrated in the N-terminal half of the protein, providing a potential sequence basis for nucleolar association. These sequence features also provide a possible explanation for AHDC1 mutant localization patterns reported by Khayat (Khayat et al. 2021b): very short truncations show diffuse localization, intermediate truncations accumulate within the nucleolus, and longer truncations retain a distribution more similar to the wildtype protein. If expressed, C-terminally truncated proteins would retain all or part of the N-terminal module while losing the C-terminal half. The concentration of nucleolar targeting features in the N-terminal half therefore provides a testable framework, both for dissecting AHDC1 nucleolar localization at the domain level and for understanding how truncating variants might affect its nucleolar functions. Intermediate truncations may preserve N-terminal targeting determinants while removing C-terminal regions that could normally be involved in modulating their accessibility or interactions. Although the contributions of individual motifs remain unresolved, these observations suggest that changes in AHDC1 architecture can alter its nucleolar targeting or retention. Fibrillarin also emerges as a candidate AHDC1 interactor from protein interaction databases, complementing our observation that endogenous AHDC1 localization is enriched near FBL positive nucleolar regions in SH-SY5Y cells.

Our results extend previous work by showing that *AHDC1* perturbation affects transcriptional and cellular phenotypes in proliferating non-differentiating cells. Collier and colleagues (Collier et al. 2022) investigated AHDC1 during RA/BMP4-induced differentiation, a transition accompanied by activation of *AHDC1* expression and the establishment of lineage specific regulatory programs. AHDC1 may contribute to the changes in chromatin responsiveness that accompany this process while also supporting transcriptional regulation in proliferating cells. Its perturbation has different consequences in these settings: mutation during differentiation is associated with altered CpG methylation, whereas depletion in proliferating SH-SY5Y cells produces extensive transcriptional changes without detectable methylation changes at the assayed sites. These observations argue against widespread changes in DNA methylation as a principal and direct mechanism underlying the acute transcriptional response to *AHDC1* perturbation. Differences between these systems are important and may also reflect cellular state, the duration of *AHDC1* perturbation or the distinct consequences of depletion and mutation.

Within this broad response, MYC associated programs may emerge as prominent readouts of *AHDC1* perturbation because of the breadth of the transcriptional networks regulated by MYC. These networks coordinate growth, metabolism and ribosome biogenesis, providing a route through which changes in the regulatory environment could be amplified into substantial transcriptional responses. Our reanalysis of the differentiation dataset shows that increased MYC family expression at day 50 is not necessarily accompanied by activation of ribosomal protein genes, which emerges only at the induced keratinocyte stage. This temporal dissociation indicates that MYC transcript abundance alone does not explain the ribosomal transcriptional response. Instead, the output of MYC associated programs may depend on additional features of the regulatory environment, including the opportunity to access chromatin, protein abundance and post-transcriptional and post-translational regulation. Their prominence therefore need not imply that MYC or ribosome biogenesis are the exclusive targets of AHDC1 function.

The relationships between responsive genes and their promoter states further support a contribution of the chromatin context. Genes downregulated after AHDC1 depletion show generally higher promoter DNA methylation, lower levels of active promoter histone marks and greater gene lengths, whereas upregulated genes are associated with higher promoter H3K27ac. Moreover, upregulated genes are also enriched among MeCP2 activated genes, while downregulated genes are enriched among MeCP2 repressed genes. These directional relationships are compatible with an increased influence of existing regulatory programs already in place at the time of AHDC1 depletion. In parallel, increased promoter nucleosome fuzziness in AHDC1 mutant cells supports a less constrained or more heterogeneous nucleosome positioning. Together, these observations indicate that the response to *AHDC1* perturbation is shaped by the pre-existing regulatory architecture of individual loci.

The spatial and biochemical association of AHDC1 with HP1α and HP1β provides an additional connection to chromatin organization. Nevertheless, AHDC1 depletion does not detectably redistribute either HP1 protein across the genome. This result is consistent with the absence of substantial changes in H3K9me3 deposition or HP1α positive nuclear body organization reported by Collier et al. in differentiating hESCs carrying mutations in AHDC1. The association with HP1 proteins may therefore reflect interaction in shared chromatin environments without requiring AHDC1 to determine the genomic distribution of the interacting complexes. In our system, direct mapping of AHDC1 occupancy in SH-SY5Y cells remains unresolved because endogenous immunoprecipitation proved technically challenging and ChIPseq with transiently expressed AHDC1-FLAG did not yield a reliable enrichment profile (data not shown). In differentiating cells, Collier et al. detected tagged AHDC1 at active promoters and enhancers, with occupancy extending beyond differentially expressed genes. Again, these findings are compatible with a broad architectural contribution to chromatin regulation, in which AHDC1 association does not translate into a uniform and specific local transcriptional outcome.

Our analyses also highlight the biological information potentially contained in sequencing libraries conventionally used as technical controls. Systematic differences in ChIPseq Input coverage may identify genomic compartments that warrant further investigation, particularly where diffuse or repetitive signals are poorly captured by peak based analyses. Input coverage reflects the combined effects of chromatin state, replication timing, fragmentation efficiency, sequence composition, copy number, mapping and library preparation. Consequently, coverage differences alone cannot establish altered accessibility, identify changes in specific chromatin marks or distinguish biological effects from technical biases. However, in our study, the biological relevance of the rDNA associated Input differences was further supported by increased ATACseq signal at rDNA loci in AHDC1 mutant differentiating cells. Although the datasets represent different experimental systems, their convergence identifies rDNA chromatin as a recurrently affected compartment. The T2T-CHM13 reference facilitates analysis of these regions, while the high sequence similarity between rDNA copies continues to limit resolution of individual chromosomal arrays.

Our observations do not establish a corresponding change in nucleolar output. Quantitative measurements of the 5’ ETS containing pre-rRNAs show no reproducible response across the two siRNAs, leaving the effect on rRNA transcription unresolved. Likewise, absolute nucleolar dimensions do not change consistently, whereas the nucleolar to nuclear size ratio increases alongside a reduction in nuclear size. The clearest connection with the nucleolus therefore concerns AHDC1 localization and chromatin properties at rDNA loci. Whether these changes affect rRNA synthesis, processing or ribosomal subunit assembly remains an important question for subsequent functional studies.

At the protein level, the response differs from the activation of biosynthetic transcriptional programs. Both independent siRNAs produce a modest reduction in puromycin incorporation relative to total protein, while proteomic analyses identify a coordinated decrease in ribosome associated proteins at the gene set level. One interpretation is that changes in the nucleolus might compromise ribosome production, so that increased transcript abundance fails to produce greater biosynthetic capacity. The association of AHDC1 with the nucleolus and its connections to chromatin, nuclear and nucleolar regulators motivate this possibility. Alternatively, reduced translation may arise earlier after AHDC1 depletion, with increased expression of ribosome biogenesis genes occurring secondarily as a compensatory response. These mechanisms are not necessarily mutually exclusive. Establishing their causal order will require measurements of chromatin, transcription and translation across matched time points and rescue experiments.

Our observations converge on a model in which AHDC1 helps maintain constraints on the engagement of chromatin by nuclear regulators. Its extensive intrinsic disorder, AT-hook motifs and associations with chromatin proteins provide a plausible basis for multivalent, context dependent, interactions that might influence the availability of opportunities for binding to the genome. A contribution to chromatin crowding represents one possible physical basis for this function. Following AHDC1 loss, reduced constraints could allow opportunistic regulatory factors, such as MYC and MeCP2, greater access to permissive regions, with the transcriptional outcome determined by the existing chromatin state and the factors already present in each cell. This model accommodates the association of responsive genes with distinct promoter states, altered nucleosome positioning and the emergence of MYC and MeCP2 associated signatures. It also accommodates both transcriptional activation and repression, because increased access could enhance the influence of both activating and repressive regulators. Such context dependence could help explain how a broadly expressed protein contributes to different cellular processes and to the multisystem manifestations of Xia-Gibbs syndrome.

Viewed in an evolutionary context, the apparent emergence of *AHDC1* in vertebrates raises the possibility that it contributed to the evolution of longer cell cycles, providing sufficient time to complete the transcription of long genes. Vertebrate evolution has been accompanied by substantial expansion of intronic sequences, increasing the length of many genes, including those involved in neuronal functions (Gelfman et al. 2011; McCoy and Fire 2020). These extended transcriptional units can require many hours to be transcribed, making their complete expression dependent on a sufficiently long interval before mitosis interrupts ongoing transcription (Shermoen and O’Farrell 1991; Tennyson et al. 1995; Abou Chakra et al. 2021). Through its proposed effects on chromatin responsiveness and growth associated programs, AHDC1 may have helped restrain cell-cycle progression and accommodate these increasing transcriptional demands. The increased proliferation and preferential downregulation of longer genes observed after AHDC1 depletion provide a rationale for investigating this possibility, although a causal relationship between these phenotypes and changes in cell-cycle duration remains to be established.

Several limitations define the scope of our interpretations. Transient depletion in proliferating SH-SY5Y cells and mutations during epidermal differentiation of hESCs represent different perturbations, and shared phenotypes may arise through distinct mechanisms. In particular, depletion does not reproduce potential effects of expressed mutant proteins. Variability in transfection efficiency may also contribute to differences in the extent of depletion across samples, potentially reducing statistical power to detect modest effects. Stable or inducible knockdown models could reduce variability associated with transient transfection, facilitate comparisons across time points and increase statistical power. The models examined do not directly establish the consequences of *AHDC1* perturbation in developing neurons. Two independent siRNAs and concordant phenotypes across systems strengthen the associations with AHDC1, while rescue and isogenic correction experiments would help establish reversibility and distinguish effects of reduced protein function from those of specific variants.

## METHODS

### Wet lab experimental procedures

#### Cell culture

Human neuroblastoma SH-SY5Y cells were obtained from ATCC® and maintained for less than one month after thawing. SH-SY5Y cells were cultured in a 1:1 mixture of Ham’s F-12 Nutrient Mix and Minimum Essential Medium (MEM) (Gibco, Cat. No. 31765027) supplemented with 15% FBS (Euroclone, Cat. No. EC5000L), 1% non-essential amino acids (Euroclone, Cat. No. ECB3054D), and 1% penicillin-streptomycin (Euroclone, Cat. No. ECB3001D). Cells were maintained at 37°C in a humidified atmosphere containing 5% CO₂ and routinely passaged using trypsin-EDTA (Sigma-Aldrich, Cat. No. T4174). Cultures were routinely tested and confirmed negative for Mycoplasma contamination.

#### siRNA-mediated AHDC1 silencing

Silencer Select pre-designed siRNAs targeting AHDC1 (siRNA1 or siAHDC1_1, assay ID s26033; siRNA2 or siAHDC1_2, assay ID s26035, Cat. No. 4392420) and a non-targeting control siRNA (siCTR, Cat. No. 4390843) were purchased from Invitrogen (Thermo Fisher Scientific). SH-SY5Y cells were seeded at 2.1 × 10^4^ cells/cm^2^ in 6-well plates and transfected the following day with 15 pmol siRNA using Lipofectamine RNAiMAX (Thermo Fisher Scientific, Cat. No. 13778075) according to the manufacturer’s instructions. Depending on the experiment, cells were harvested at 24, 48 and 72 h post-transfection. RNA and protein were isolated from the same transfected culture for each biological replicate. For RNAseq, three biological replicates per condition were generated for the siAHDC1_1 experiment and four biological replicates per condition for the siAHDC1_2 experiment. For ChIPseq, silenced samples were transfected with the two siRNAs in combination.

#### Plasmid transfection

A pcDNA3.1-based construct (GenScript Biotech Corporation, AHDC1 ORF, based on NM_00137128.1) encoding C-terminally FLAG-tagged AHDC1 (AHDC1-FLAG) and the corresponding empty vector control were used for transient transfection experiments. SH-SY5Y cells were seeded at 3.6 × 10⁵ cells/cm^2^ in 6-well plates and transfected the following day with 1 μg plasmid DNA using Lipofectamine 3000 (Thermo Fisher Scientific, Cat. No. L3000008) according to the manufacturer’s instructions.

#### Cell proliferation assay

The effect of AHDC1 knockdown on cell proliferation was assessed by trypan blue exclusion. SH-SY5Y cells were seeded in 60 mm culture dishes at approximately 1.2 × 10^4^ cells/cm^2^ and allowed to adhere overnight under standard culture conditions (37°C, 5% CO₂). Cells were transfected the following day with 15 pmol siRNA using Lipofectamine RNAiMAX (Invitrogen) according to the manufacturer’s instructions. Proliferation was evaluated at 24, 48, and 72 h post-transfection. At each time point, cells were washed twice with PBS, trypsinized for 5 min, resuspended in complete growth medium, and centrifuged (250 × g, 5 min). The supernatant was removed and the pellet was resuspended in fresh medium. An aliquot of the suspension was mixed with trypan blue solution (0.4% w/v; Thermo Fisher Scientific, Cat. No. 189350250), and 10 μL of the mixture was loaded onto each of the two chambers of a Bürker hemocytometer. Non-viable cells stained blue, whereas viable cells remained unstained. Cells were counted in six quadrants under light microscopy (10×, Leica), and the average count multiplied by the dilution factor was used to calculate the total number of viable cells.

#### Surface Sensing of Translation (SUnSET) Assay

SH-SY5Y cells were seeded in 6-well plates at a density of 1.2 × 10^4^ cells/cm^2^ and allowed to adhere overnight. Cells were then transfected with control siRNA or AHDC1-targeting siRNA, as described above. After 48 h, cells in the exponential growth phase (confluency less than 80%) were incubated with culture medium containing 5 µg/mL puromycin (MilliporeSigma, Cat. No. P8833) at 37°C for 15 min. Cells were then washed with PBS containing 5 µM cycloheximide (Thermo Fisher, Cat. No. J66901.03) to block protein translation and collected using trypsin-EDTA. Cell lysates were then subjected to SDS-PAGE, with 15 µg of total protein loaded per sample, and western blotting to evaluate puromycin incorporation. Puromycin signal intensity was normalized to the total protein signal detected by Ponceau red staining (PanReacApplyChem, Cat. No. A2935) of the corresponding lane using ImageJ.

#### RNA extraction, reverse transcription, and quantitative real-time PCR (RT-qPCR)

Total RNA was extracted using the RNeasy Mini Kit (QIAGEN, Cat. No. 74106) according to the manufacturer’s instructions, including on-column DNase treatment with the RNase-Free DNase Set (QIAGEN, Cat. No. 79256). RNA concentration and purity were assessed using a NanoDrop ND-2000 spectrophotometer (Thermo Fisher Scientific). First-strand cDNA synthesis was performed from purified RNA using the SuperScript™ III First-Strand Synthesis SuperMix for qRT-PCR (Thermo Fisher Scientific, Cat. No. 11752050) according to the manufacturer’s protocol. RT-qPCR was performed using PowerUp SYBR Green Master Mix (Applied Biosystems) on a CFX96 Touch Real-Time PCR Detection System (Bio-Rad). Reactions were carried out using either 1 or 10 ng of cDNA template, depending on the target analyzed. For 5’ ETS pre-rRNA quantification, 1 ng of cDNA was used, whereas 10 ng was used for the other targets. The same amount of cDNA was loaded for the corresponding reference gene in each case. Each primer was added at a final concentration of 0.5 μM. Cycling conditions consisted of an initial activation step at 50°C for 2 min and 95°C for 2 min, followed by 40 cycles of 95°C for 15 s and 60°C for 30 s. Melting curve analysis was performed at the end of each run to verify amplification specificity. All samples were analyzed in technical duplicate, and primer efficiencies were assessed using serial dilutions of cDNA templates. Relative gene expression levels were calculated using the 2^-ΔΔCt^ method. Primer sequences are provided in Table 1.

**Table 1.**
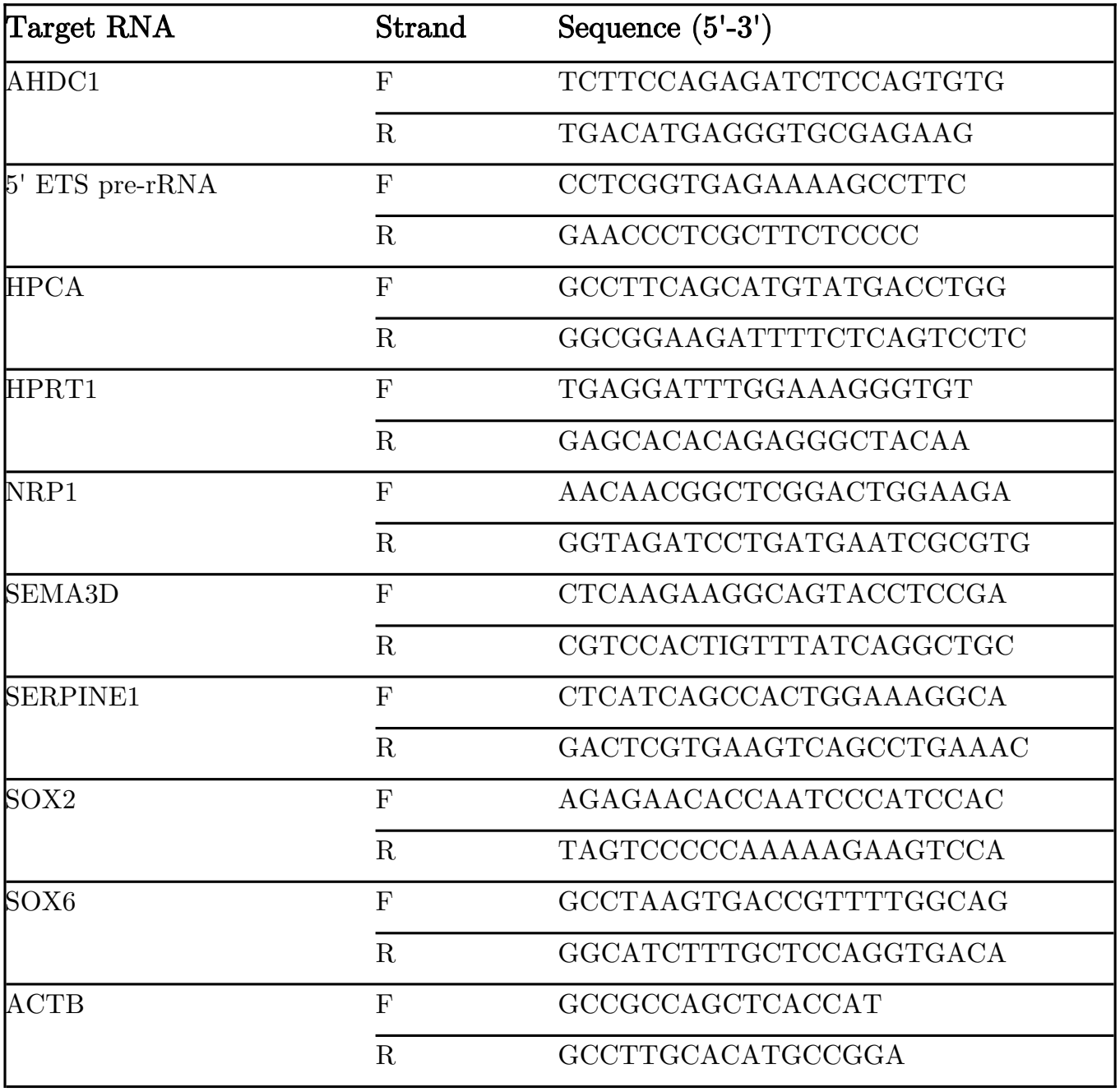
Primers used for RT-qPCR.

#### RNAseq library preparation and sequencing

Total RNA from SH-SY5Y cells transfected with siAHDC1_1, siAHDC1_2, or siCTR was extracted and quantified as described above. RNA integrity was assessed using the RNA integrity number (RIN) on an Agilent 2100 Bioanalyzer (Agilent Technologies). Poly(A)+ RNA was isolated and strand-specific libraries were prepared following the manufacturer’s protocols. The siAHDC1_1 experiment used the TruSeq Stranded mRNA kit (Illumina), and the siAHDC1_2 experiment used the Illumina Stranded mRNA Prep kit (Illumina). Libraries were sequenced as 2 × 150 bp paired-end reads on an Illumina NovaSeq 6000.

#### DNA extraction and methylation array

Total DNA was extracted using the DNeasy 96 Blood & Tissue Kit (QIAGEN, Cat. No. 69506) according to the manufacturer’s instructions. DNA concentration and purity were assessed using a NanoDrop ND-2000 spectrophotometer (Thermo Fisher Scientific). DNA methylation profiling was performed at the IRCCS Children’s Hospital Burlo Garofolo (Trieste) using the Infinium MethylationEPIC v2.0 Kit (Illumina) according to the manufacturer’s instructions. Samples at approximately 200 ng/μL were prepared in a total volume of 100 μL and processed for bisulfite conversion prior to hybridization. Samples included siCTR and the two independent *AHDC1* silencing conditions (siAHDC1_1 and siAHDC1_2).

#### Protein extraction and western blotting

Cells were washed with phosphate-buffered saline (PBS) and lysed in SDS lysis buffer (62.5 mM Tris-HCl pH 6.8, 2% SDS) supplemented with protease inhibitors (coOmplete EDTA-free Protease Inhibitor Cocktail, Roche, Cat. No. 11873580001). Lysates were mechanically sheared to reduce viscosity, heated at 95°C for 5 min, and centrifuged at 12,000 × g for 5 min. Protein concentration was determined using the Pierce BCA Protein Assay Kit (Thermo Fisher Scientific, Cat. No. 23227). Samples were mixed with Laemmli buffer 4× (0.250 M Tris base; 0.28 M SDS; 40% glycerol; 20% 2-mercapto-ethanol; 0.002% Bromophenol blue) and heated at 95°C for 5 min before electrophoresis. For western blot analysis, 15-30 μg of total protein were separated by SDS-PAGE and transferred onto AmershamTM ProtranTM 0.2 µm nitrocellulose (NC) (Amersham Protran, Cat. N°. 10600001) or Immobilon®-P polyvinylidene difluoride (PVDF) transfer membranes (Merck Millipore, Cat. No. IPVH00010). Membranes were blocked in 5% non-fat milk or 3% BSA (bovine serum albumin; Sigma-Aldrich, Cat. No. 05470) in TBS-T (Tris-buffered saline containing 0.1% Tween-20) and incubated overnight at 4°C with the primary antibodies listed in Table 2. Following washing, membranes were incubated with horseradish peroxidase-conjugated secondary antibodies (Dako, Cat. No. P0447, P0448) for 1 h at room temperature. Immunoreactive bands were detected using enhanced chemiluminescence reagents ECL (Cytiva, Cat. No. RPN2106) or ECL Select (Cytiva, Cat. No. RPN2235) and imaged using a Uvitec Alliance system. Vinculin and β-actin were used as loading controls for protein normalization. Densitometric quantification was performed using ImageJ (Fiji): for each sample, the area under the curve of each band was determined using the Analyze Gels function and normalized to the area under the curve of the corresponding housekeeping protein band, in accordance with established guidelines (COL05698 0118, Invitrogen).

**Table 2.**
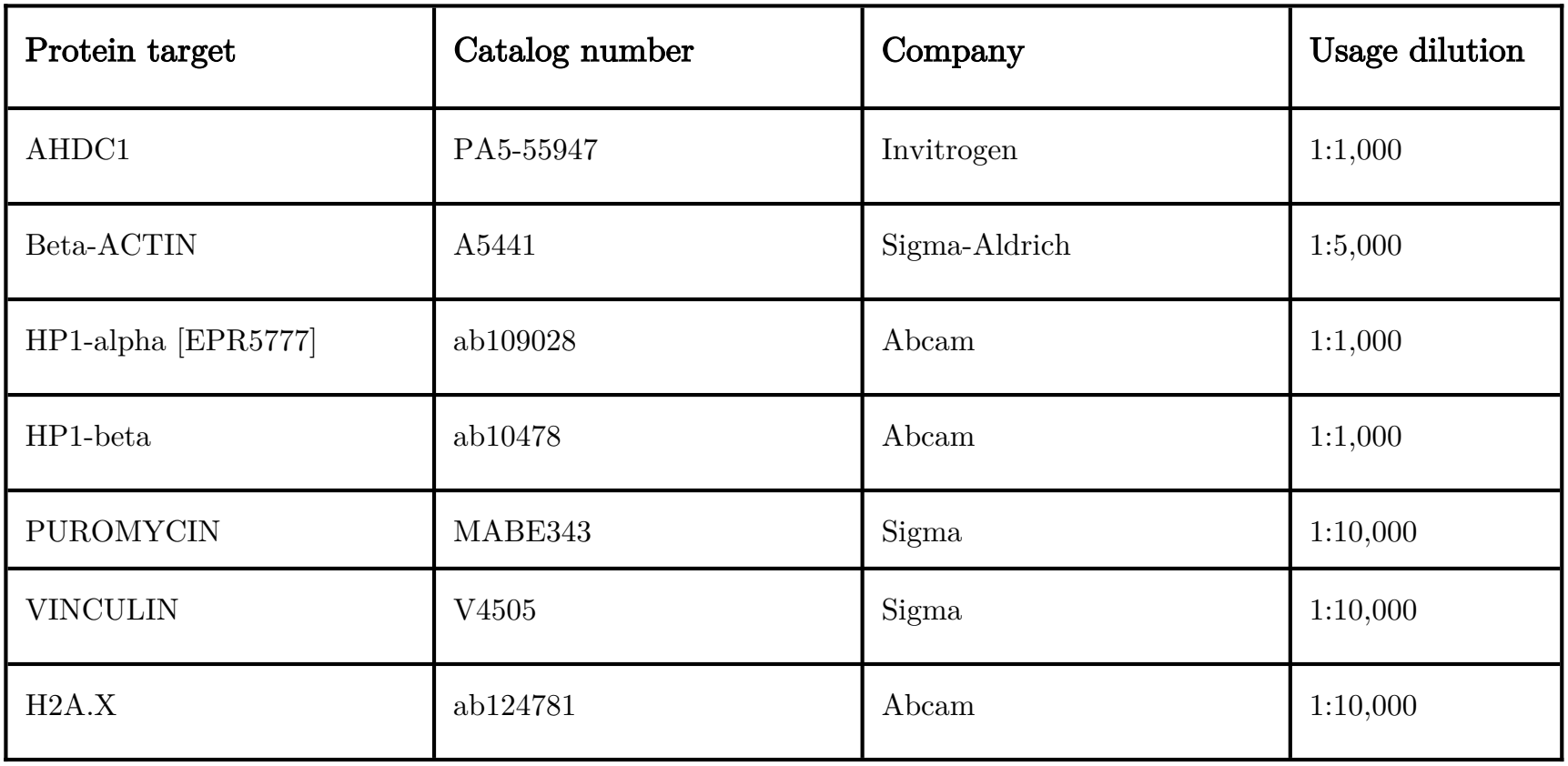
Primary antibodies used for western blotting.

#### Subcellular fractionation

SH-SY5Y cells were washed with ice-cold PBS and harvested by centrifugation (120 × g, 5 min). Cell pellets were resuspended in PBS, and an aliquot (1/10 of the suspension) was retained for total protein lysate preparation. Cells were washed twice with ice-cold PBS (1,500 × g, 3 min, 4°C) and resuspended in hypotonic RSB buffer (10 mM Tris-HCl pH 7.4, 10 mM NaCl, 3 mM MgCl₂) for 3 min on ice. Cells were centrifuged (1,500 × g, 3 min, 4°C) and the pellet was resuspended in RSBG-40 buffer (10 mM Tris-HCl pH 7.4, 10 mM NaCl, 3 mM MgCl₂, 10% glycerol, 0.5% NP-40, 0.5 mM DTT) at 4× pellet volume and incubated on ice. After centrifugation (4,500 × g, 3 min, 4°C), the supernatant was collected as the soluble cytoplasmic fraction. The pellet was then resuspended in 9/10 RSBG-40 supplemented with 1/10 detergent solution (3.3% sodium deoxycholate, w/w; 6.6% Tween 40, v/v) and incubated on ice for 5 min. After centrifugation (4,500 × g, 3 min, 4°C), the supernatant was combined with the soluble cytoplasmic fraction to generate the total cytoplasmic fraction. The remaining pellet was washed twice with RSBG-40 and centrifuged (9,300 × g, 5 min, 4°C) to obtain the nuclear fraction, which was resuspended in RSBG-40 buffer. All fractions were stored at -80°C until analysis. Fraction purity was assessed by western blot using H2AX and vinculin as nuclear and cytoplasmic markers, respectively.

#### Co-immunoprecipitation

SH-SY5Y cells were seeded at 3.3 × 10^4^ cells/cm^2^ in a T75 flask and transfected with AHDC1-FLAG or empty vector control as described above. Cells were lysed in ice-cold lysis buffer (50 mM Tris-HCl pH 7.4, 150 mM NaCl, 1 mM EDTA, 1% Triton X-100) supplemented with protease inhibitors (cOmplete EDTA-free Protease Inhibitor Cocktail, Roche, Cat. No. 11873580001). Lysates were incubated for 30 min at 4°C with rotation and clarified by centrifugation (12,000 × g, 10 min, 4°C). An aliquot of each lysate was retained as an input control. FLAG-tagged protein complexes were immunoprecipitated using ANTI-FLAG M2 affinity gel (Sigma-Aldrich, Cat. No. A2220). Briefly, 1 mg of total protein lysate was incubated overnight at 4°C with pre-equilibrated anti-FLAG resin with rotation. Beads were washed three times with Tris-buffered saline (TBS), and bound proteins were eluted by boiling in Laemmli sample buffer for 5 min at 95°C. Input and immunoprecipitated fractions were analyzed by western blotting.

#### Sample preparation for LC-MS/MS proteomics

Proteomic analyses were performed at the TIGEM Proteomics Facility (TIGEM, Naples). Whole-cell protein extracts were prepared from SH-SY5Y cells as described above, and protein concentration was determined using the Pierce BCA Protein Assay Kit (Thermo Fisher Scientific). For each cell line, four biological replicates were analyzed for each condition (siCTR, siAHDC1_1, and siAHDC1_2). For each sample, 50 μg of total protein were precipitated in ice-cold acetone overnight at -20°C, followed by reduction and alkylation in guanidine hydrochloride buffer containing tris(2-carboxyethyl) phosphine (TCEP) and chloroacetamide (CAA). Proteins were digested overnight at 37°C using Lys-C and trypsin (1:100 enzyme-to-protein ratio). Peptides were purified using StageTips, dried by vacuum centrifugation, and resuspended in 0.1% formic acid prior to LC-MS/MS analysis.

#### Chromatin immunoprecipitation (ChIP) and ChIPseq library preparation

ChIPseq experiments were performed in SH-SY5Y cells under two conditions, control (siCTR) and *AHDC1* silencing (siAHDC1_1 + siAHDC1_2), with two biological replicates per condition. SH-SY5Y cells were grown in 4 × 10-cm dishes (7.2 × 10⁶ cells per condition) and crosslinked directly in culture medium with 1% formaldehyde for 15 min, followed by quenching with 0.125 M glycine for 5 min. Cells were washed in PBS, collected by centrifugation (3,000 × g, 10 min, 4°C), and sequentially lysed in buffer I (50 mM HEPES pH 7.5, 10 mM NaCl, 1 mM EDTA, 10% glycerol, 0.5% NP-40, 0.25% Triton X-100, supplemented with protease inhibitors) and buffer II (10 mM Tris-HCl pH 8.0, 200 mM NaCl, 1 mM EDTA, 0.5 mM EGTA, supplemented with protease inhibitors). Nuclei were recovered by centrifugation (180 × g, 10 min, 4°C) and chromatin was solubilized in lysis buffer III (10 mM Tris-HCl pH 8.0, 200 mM NaCl, 1 mM EDTA, 0.5 mM EGTA, 0.1% sodium deoxycholate, 0.5% N-lauroyl sarcosine, supplemented with protease inhibitors). Chromatin was sheared to 100-300 bp fragments using a Bioruptor Pico (Diagenode; 15 s ON/30 s OFF, 10 cycles). Immunoprecipitations were performed overnight at 4°C using 2 μg of anti-HP1α (CBX5; Abcam), anti-HP1β (CBX1; Abcam), or normal rabbit IgG (Cell Signaling Technology) as a negative control; an aliquot of sheared chromatin was retained as matched Input for each sample. Immune complexes were recovered with blocked Protein G Dynabeads (Thermo Fisher Scientific, Cat. No. 10004D), sequentially washed (low-salt, high-salt, and TE buffers), and eluted in ChIP elution buffer (10 mM Tris-HCl pH 8.0, 300 mM NaCl, 5 mM EDTA, 0.5% SDS). Crosslinks were reversed overnight at 65°C in the presence of 5 M NaCl, followed by RNase A and Proteinase K treatment. DNA was purified using the NucleoSpin Gel and PCR Clean-up Kit (Macherey-Nagel, Cat. No. 740609) and its quality was assessed using an Agilent 2200 TapeStation. Libraries were prepared using the ThruPLEX DNA-seq kit (Takara, Cat. No. R400675) and sequenced on an Illumina NovaSeq 6000 platform (150 bp paired-end reads). The resulting dataset comprised, for each condition, two biological replicates each for CBX5, CBX1, and matched Input libraries.

#### Immunofluorescence and confocal microscopy

SH-SY5Y cells were seeded on 12-mm glass coverslips in 12-well plates (1 × 10^4^ cells/cm^2^). Cells were fixed in 4% paraformaldehyde for 15 min at room temperature (RT) and washed three times with PBS with Ca^2+^ and Mg^2+^ (3x). Residual aldehydes were quenched with 0.1 M glycine for 5 min, and cells were permeabilized with 0.2% Triton X-100 for 7 min at RT. Blocking was performed in 1% bovine serum albumin (BSA), 10% FBS and Triton X-100 in PBS for 1 h at RT. Cells were incubated overnight at 4°C with primary antibodies diluted in blocking buffer: anti-AHDC1 (Invitrogen, PA5-55947, 1:100), anti-CBX1/HP1β (Abcam, ab10478, 1:200), anti-Fibrillarin (Abcam, ab4566, 1:200), anti-HP1α (Abcam, ab109028, 1:250), and anti-FLAG (Cell Signaling Technology, 8146S, 1:800). After three PBS washes, cells were incubated with Alexa Fluor 488-, 594- or 647-conjugated goat anti-mouse or goat anti-rabbit IgG secondary antibodies (1:1000; Thermo Fisher Scientific, Cat. No. A11029, A11032, A32728, A11034, A11037) for 45-60 min at RT in the dark. Nuclei were counterstained with DAPI (0.5 mg/mL, 5 min) (Merck-Sigma, Cat. No. 32670). Coverslips were washed in PBS and water, mounted using Vectashield (Vector Laboratories, Cat. No. H-1000-10), and stored at 4°C until imaging. Imaging was performed using a Nikon AX confocal microscope with a 60×/1.42 NA oil-immersion objective. Single optical sections and z-stacks (15-20 slices, 0.25 μm step, 512×512 or 1024×1024 pixels) were acquired under identical settings within each experiment.

### Computational analyses

#### Immunofluorescence image analysis

Quantification of AHDC1 and HP1 colocalization was performed using the Volocity Software 7 (Quorum Technologies Inc.). The remaining analyses were performed on three-dimensional immunofluorescence images using a semi-automated Python-based pipeline implemented in Napari (version 0.5.6). For the nuclear and nucleolar analysis, image voxel dimensions were set to 0.29 × 0.29 × 0.25 µm (X, Y, Z), based on the microscopy acquisition settings. Nuclei were segmented from the DAPI channel using 3D median filtering (radius = 1 voxel), followed by Otsu thresholding, removal of objects smaller than 800 voxels and morphological closing (radius = 1 voxel). Touching nuclei were separated using the distance-transform watershed algorithm, with a minimum distance of 17 voxels between local maxima. Nuclei touching the image boundaries were excluded. Segmentation results were manually inspected in Napari, and any remaining segmentation errors were corrected using the merge and split label tools provided by the napari-segment-blobs-and-things-with-membranes plugin. FBL-positive regions were segmented within the manually corrected nuclear masks. FBL signal was smoothed using a 3D Gaussian filter (σ = 0.5 voxels), followed by Otsu thresholding performed independently for each nucleus. Objects smaller than 15 voxels were removed, and connected FBL-positive voxels were grouped into individual 3D objects using connected-component labeling (connectivity = 2). Each FBL-positive object was then assigned to its corresponding nucleus, and measurements including object number and volume were extracted and summarized at the single-nucleus level. To test for enrichment of AHDC1 signal near FBL-positive regions, the brightest AHDC1 voxels were identified within each nucleus as those with fluorescence intensity above the 95th percentile of the nuclear intensity distribution. The distance from each nuclear voxel to the nearest FBL-positive voxel was calculated using the physical voxel dimensions, 0.29 × 0.29 × 0.25 µm (X, Y, Z). Nuclear voxels were grouped into distance intervals from FBL-positive regions (0-1, 1-2, 2-3, 3-4, 4-5, >5 µm), and the percentage of bright AHDC1 voxels was calculated relative to the total number of nuclear voxels in each interval. For the DAPI-based cell-cycle staging, cell-cycle distribution was estimated from the integrated DAPI fluorescence intensity of nuclei, used as a proxy for DNA content, following Roukos et al. (2015). For each treatment and technical replicate, the highest peak of the DAPI intensity distribution was identified and assumed to represent the G1 population. The integrated DAPI intensity of each nucleus was then divided by the intensity at this peak to obtain relative DAPI intensity. Cell-cycle gates were defined by visual inspection of the normalized DAPI intensity distributions of control cells and applied to all conditions. Based on relative DAPI intensity distribution, nuclei were assigned to G1-like (0.45-1.35), S-like (1.35-1.75), or G2/M-like (1.75-2.70) populations. The code used for the immunofluorescence image analysis is available on Zenodo and GitHub at https://zenodo.org/records/25053502.

#### Reference genomes and annotations

Bulk RNAseq and all chromatin-based analyses (ChIPseq and ATACseq) were performed using the T2T-CHM13 v2.0 human reference genome (Homo_sapiens-GCA_009914755.4-unmasked.fa.gz) downloaded from Ensembl Rapid Release (Harrison et al. 2024). The T2T genome reference provides a complete representation of centromeric, pericentromeric, and rDNA regions. Gene annotations were obtained from the corresponding Ensembl T2T-CHM13 gene set (Homo_sapiens-GCA_009914755.4-2022_07-genes.gtf.gz). The remaining files were downloaded from the GitHub archive of the Telomere-to-telomere consortium CHM13 project: repetitive element annotation using RepeatMasker generated on the T2T-CHM13 assembly (chm13v2.0_RepeatMasker_4.1.2p1.2022Apr14.bed); ribosomal DNA (rDNA) cluster coordinates on acrocentric chromosomes (chr13, chr14, chr15, chr21, chr22) were obtained from the CenSat v2.1 annotation file (chm13v2.0_censat_v2.1.bed) while chromosome bands were obtained from the cytobands file (chm13v2.0_cytobands_allchrs.bed). For all analyses involving ribosomal protein genes (RPGs), the gene set was defined using the curated “Ribosomal proteins” gene group provided by the HUGO Gene Nomenclature Committee (HGNC) (Seal et al. 2023), which includes all annotated ribosomal protein genes. These lists were used consistently across all analyses.

#### Bulk RNAseq processing and alignment

Raw FASTQ files were assessed for quality using FastQC (v0.12.1) and QoRTs (v1.3.6) (Hartley and Mullikin 2015). Reads were aligned to the T2T-CHM13 v2.0 reference genome and the annotated GTF using STAR (v2.7.11b) (Dobin et al. 2013) with a series of parameters chosen mainly as suggested in the ENCODE project but allowing a single alignment in the output for multimapping reads: a maximum mismatch fraction of 4% per read (-outFilterMismatchNoverReadLmax 0.04) with the absolute mismatch limit disabled (-outFilterMismatchNmax 999); intron sizes between 20 bp and 1 Mb (-alignIntronMin 20, -alignIntronMax 1000000) and a maximum mate gap of 1 Mb (-alignMatesGapMax 1000000); an increased number of allowed multiple alignments (-outFilterMultimapNmax 1000, -winAnchorMultimapNmax 1000), with a single alignment per read reported in the output BAM (-outSAMmultNmax 1); and chimeric alignment detection enabled (-chimSegmentMin 50, -chimOutType Junctions). Gene level read counts were generated during alignment using the STAR built-in quantification mode (-quantMode GeneCounts). Output was produced as coordinate-sorted BAM files including unmapped reads (-outSAMtype BAM SortedByCoordinate, -outSAMunmapped Within), then sorted and indexed with SAMtools (v1.20) (Li et al. 2009).

#### Differential expression analysis

Differential gene expression analysis was performed using DESeq2 (v1.42.1) (Love et al. 2014). For each siRNA experiment, gene counts were modeled using a negative binomial generalized linear model with the design formula ∼ condition, where condition represents siAHDC1 versus siCTR. Size factors were estimated using the median-of-ratios method. Statistical significance was assessed using Wald tests, and p values were adjusted for multiple testing using the Benjamini-Hochberg procedure. Genes with an adjusted p value < 0.05 were considered differentially expressed. To minimize siRNA-specific off-target effects, only genes significantly deregulated in both siRNA experiments with concordant log₂ fold change direction were retained for downstream analyses.

#### Functional enrichment analyses

Gene set enrichment analysis (GSEA) (Subramanian et al. 2005) was performed on pre-ranked gene lists ordered by DESeq2 Wald statistics using the gseGO function from clusterProfiler (v4.10.1) (Yu et al. 2012). Enrichment was tested against Gene Ontology Biological Process, Cellular Component, and Molecular Function gene sets using the org.Hs.eg.db annotation package. Gene sets containing fewer than 10 or more than 800 genes were excluded. Significance was evaluated using permutation based enrichment scores with Benjamini-Hochberg correction, and terms with an adjusted p value < 0.05 were considered significant. Over-representation analyses were performed using Enrichr (Kuleshov et al. 2016) on genes significantly deregulated in both siRNA experiments with concordant log₂ fold change direction (adjusted p value < 0.05). Upregulated and downregulated gene sets were analyzed separately. The ChEA 2022 and DSigDB databases were used to identify enriched transcription factor targets and compound-associated signatures. Additionally, gene sets of MECP2-activated and MECP2-repressed genes were used to test for enrichment among differentially expressed genes (Liu et al. 2024). For all enrichment analyses, an adjusted p value < 0.05 was considered statistically significant.

#### Proteomic data processing and differential protein abundance

Raw mass spectrometry data were processed using MaxQuant with the Andromeda search engine against the UniProt Homo sapiens reference proteome supplemented with common contaminants. Carbamidomethylation of cysteine residues was specified as a fixed modification, whereas methionine oxidation and protein N-terminal acetylation were included as variable modifications. Peptide and protein identifications were filtered at a false discovery rate (FDR) of 1%. Each siRNA was compared with siCTR using linear models and empirical Bayes moderated t-statistics as implemented in limma (Ritchie et al. 2015), with an intensity-dependent variance trend (eBayes, trend = TRUE). P values were adjusted with the Benjamini-Hochberg method.

#### Gene set enrichment analysis of proteomic data

For each cell line and siRNA, the four comparisons were analyzed independently. Proteins were ranked by the limma moderated t-statistic of the siRNA versus siCTR comparison. Gene set enrichment analysis was performed on Gene Ontology terms (biological process, molecular function and cellular component analyzed together) with the gseGO function of clusterProfiler, which uses the fgsea algorithm. Gene sets of 15-500 genes were tested, and p values were adjusted with the Benjamini-Hochberg method across all tested terms. Terms with an adjusted p value < 0.05 were considered significant.

#### Protein-protein interaction database analysis

Protein-protein interaction (PPI) information for AHDC1 was retrieved from BioGRID (v4.4), IntAct (v1.0.3), and STRING (v11.5) (Szklarczyk et al. 2023). All queries were performed in March 2022 using AHDC1 as the search term and restricting results to Homo sapiens. Reported AHDC1 interactors were compiled manually for downstream analyses.

#### Reanalysis of public bulk RNAseq data

Public bulk RNAseq data from Collier et al. (Collier et al. 2022) were retrieved from the European Nucleotide Archive (ENA; accession PRJNA748410). The dataset includes *AHDC1* mutant and matched wildtype samples profiled across multiple stages of epidermal differentiation: human embryonic stem cells (hESCs), day 7, day 50, and induced keratinocytes (iKC) with two biological replicates per stage and condition. Raw reads were processed using the same quality control, alignment, and quantification workflow applied to the SH-SY5Y datasets. Differential expression was evaluated independently at each differentiation stage using DESeq2 (design formula ∼ condition, mutant versus wildtype), with median-of-ratios size factor estimation, Wald tests, and Benjamini-Hochberg correction. Genes with an adjusted p value < 0.05 were considered differentially expressed.

#### ChIPseq read alignment and quality control

Raw sequencing reads were assessed using FastQC (v0.12.1) to evaluate base quality, sequence composition, and potential technical biases. Reads were aligned to the T2T-CHM13v2.0 genome assembly using minimap2 (v2.30-r1287) (Li 2018) with the short-read preset, increasing the maximum fragment length to 5,000 bp and suppressing secondary alignments in the output (-ax sr -F 5000 --secondary=no). Under these settings, a single primary location is reported for multimapping reads; when several candidate locations score equally well, one of them is selected pseudo-randomly. BAM files were sorted and indexed using SAMtools (v1.20). Library-level quality control was performed using the ChIPQC Bioconductor package (Carroll et al. 2014). Alignment metrics were collected for each sample, including total mapped reads, properly paired reads, and insert size distributions. Insert sizes were extracted from properly paired alignments (SAM flag 0x2) using template length (TLEN > 0), and distributions were compared across targets and conditions using custom R scripts to verify consistency between replicates and ChIP targets.

#### Peak-based ChIPseq analysis and differential binding

Peaks were called with MACS3 (v3.0.3) (Zhang et al. 2008) using each ChIP sample against its matched Input control. Peak calling was performed in paired-end mode (-format BAMPE) with the broad peak option (-broad -broad-cutoff 0.05), appropriate for HP1-associated chromatin domains. Duplicate reads were handled using the default automatic setting (-keep-dup auto), and signal tracks were generated with the -bdg option. The effective genome size was set to 3.05 × 10⁹ to match the T2T-CHM13 assembly. Differential binding analysis was performed using the DiffBind Bioconductor package (Ross-Innes et al. 2012). MACS3 peaks were imported through a sample sheet and read counting was performed with dba.count (summits = FALSE) to preserve the original broad peak coordinates. Samples were normalized with the default DiffBind procedure, and differential analysis was carried out using the DESeq2 method implemented in DiffBind, comparing siAHDC1 and siCTR while accounting for replicate structure. Blacklist and graylist filtering were disabled. Significant peaks were considered those showing a corrected p value < 0.05. To evaluate whether apparent differential peaks reflected genuine redistribution of HP1 signal or variation in background signal, representative loci were visualized with pyGenomeTracks (Lopez-Delisle et al. 2021), comparing ChIP and matched Input profiles across conditions.

#### ChIPseq signal quantification and ChIP enrichment over Input (EOI) analysis

ChIPseq signal was also quantified using featureCounts from the Subread package (v2.1.1) (Liao et al. 2019) using the -p (isPairedEnd), -M (countMultiMappingReads) and -O (allowMultiOverlap) parameters. Three complementary annotations dividing the genome into regions were used with the same counting parameters: gene bodies from the T2T gene annotation for gene-centric analyses; non-overlapping 100 kb genomic windows across the T2T assembly for genome-wide analyses and RepeatMasker annotations for repeat-focused analyses. This multi-level quantification allowed gene level, window based, and repeat-based analyses to be performed with a uniform counting strategy across all samples and conditions. For each annotation, for each condition (siAHDC1 and siCTR) and each HP1 isoform (CBX1 and CBX5), ChIPseq enrichment was quantified by comparing ChIP signal to the matched Input using DESeq2. Gene-, window-, or repeat-level count matrices generated with featureCounts were used as input. To account for differences in sequencing depth, library size estimates obtained from the total number of mapped reads reported in the featureCounts summary files were supplied to DESeq2 as size factors. Resulting log₂ fold change values represent relative enrichment or depletion of ChIP signal compared to Input after depth normalization. Significance was assessed using Wald tests with Benjamini-Hochberg correction considering as significant windows showing a corrected p value < 0.001.

#### Genome-wide visualization of HP1 enrichments

For the sake of visualization we have shown HP1 enrichment over Input across the whole genome, classifying the non-overlapping 100 kb windows tiling the T2T-CHM13v2.0 autosomes and chromosome X. For each of the four ChIP versus Input contrasts (siCTR CBX5, siCTR CBX1, siAHDC1 CBX5 and siAHDC1 CBX1), each window was called enriched, depleted or not significant from the DESeq2 EOI results described above using the Benjamini-Hochberg adjusted p value threshold < 0.001. The windows were plotted as four concentric rings around a CHM13v2.0 cytoband ideogram using the R package circlize (Gu et al. 2014).

#### Differential coverage between conditions

We also used DESeq2 to test for differences in coverage across non-overlapping 100 kb genomic windows between siAHDC1 and siCTR samples. We performed separate analyses for CBX1 ChIP, CBX5 ChIP and Input libraries using the corresponding featureCounts count matrices. For each library type, log₂ fold changes represented relative coverage in siAHDC1 compared with siCTR. These comparisons allowed discrimination between changes in HP1-associated coverage and differences in Input coverage between siAHDC1 and siCTR. Size factors were derived from featureCounts library sizes as above, and significance was assessed using Wald tests with Benjamini-Hochberg correction using a significance threshold of an adjusted p value < 0.05.

#### ATACseq analysis

Public ATACseq data from AHDC1 mutant and wildtype cells (Collier et al. 2022) were reanalyzed to quantify genome-wide changes in chromatin accessibility. The analysis was restricted to Day 7 samples, with two biological replicates per genotype. Paired-end reads were aligned to the T2T-CHM13 v2.0 assembly with minimap2 (v2.30-r1287), using the same parameters as for the ChIPseq data. Alignments were coordinate-sorted and indexed with SAMtools (v1.20). Accessibility was quantified with the window based approach used for the ChIPseq data. The genome was divided into non-overlapping 100 kb windows, and reads were counted in each window with featureCounts using the same parameters as described for the ChIPseq data analysis. Differential accessibility between AHDC1 mutant and wildtype samples was tested with DESeq2. We used a negative binomial generalized linear model (design ∼ condition), size factors estimated with the poscounts method, Wald tests and Benjamini-Hochberg correction. Windows showing an adjusted p value < 0.05 were considered significant.

#### rDNA and ribosomal protein gene analyses in ATACseq and ChIPseq data

ATACseq and ChIPseq datasets were analyzed with a specific focus on ribosome-related genomic regions. Signal was examined at annotated rDNA loci on acrocentric chromosomes using the 100 kb window based approach. For ATACseq, window counts were converted to counts per million and visualized as continuous chromosomal profiles to compare accessibility between wildtype and AHDC1 mutant samples at rDNA regions; differences in signal within rDNA containing windows were evaluated using the Wilcoxon rank-sum test. For ChIPseq, *locus* level normalized counts were extracted for the HGNC annotated ribosomal protein gene set and compared between siAHDC1 and siCTR conditions, separately for Input, CBX5, and CBX1 libraries; distributions were visualized as boxplots (ggplot2) and differences evaluated using Wilcoxon rank-sum tests. ChIPseq signal was additionally examined across rDNA loci using the same window based strategy applied to ATACseq, enabling direct comparison across acrocentric chromosomes.

#### Nucleosome analysis

Nucleosome positioning analysis was performed using NucleoATAC (Schep et al., 2015) on the ATACseq dataset, focusing on promoter regions of protein-coding genes, defined as 1,500 bp upstream and 500 bp downstream of transcription start sites (TSSs). Nucleosome calls were filtered based on a z-score ≥ 3 and a log-likelihood ratio > 0. For the statistical comparison, nucleosome fuzziness values were extracted for each promoter, for each biological replicate, and the median fuzziness of the two replicates was calculated for each sample type. Differences between wildtype and AHDC1 mutant cells were tested using Welch’s t-test comparing the two distributions of median promoter fuzziness.

#### DNA methylation array analysis

Raw IDAT files were analyzed using the Bioconductor packages minfi (Aryee et al. 2014), limma (Ritchie et al. 2015), and missMethyl (Phipson et al. 2016). Experimental covariates, including replicate identity and array batch (Chip), were extracted from sample annotations and incorporated into downstream modeling. Raw signal intensities were imported with read.metharray.exp, and initial quality control was performed on unnormalized data, including inspection of methylated and unmethylated signal distributions, detection p value profiles, control probe performance, and beta-value density distributions. Probes failing detection thresholds (detection p value > 0.01) were removed prior to normalization. Signal intensities were normalized using the SWAN method. Ratio sets were generated with ratioConvert, and both M-values and beta values were extracted; M-values were used for statistical modeling, whereas beta values were used for visualization and quality assessment. Principal component analysis on M-values was used to evaluate sample clustering and potential batch effects. Differential methylation analysis was conducted with linear modeling in limma, incorporating biological condition and technical covariates (∼0 + Condition + Rep + Chip). Contrasts were tested separately for siAHDC1_1 versus siCTR and siAHDC1_2 versus siCTR, with Benjamini-Hochberg correction. Results were visualized as volcano plots of M-value log fold changes against adjusted p values.

#### Promoter DNA methylation of AHDC1-responsive genes

EPICv2 probe coordinates were converted from hg38 to T2T-CHM13v2.0 with liftOver, keeping only uniquely mapped probes. For each gene, the promoter was defined as the region from -1,500 to +500 bp around the TSS of the canonical transcript, and the CpG closest to the TSS among probes passing quality control was selected (one CpG per gene). Methylation was expressed as the mean β value of the three replicates of each condition. Protein-coding genes with an adjusted p value below 0.05 in both siRNA comparisons and concordant fold change directions were classified as downregulated or upregulated, and all other expressed protein-coding genes formed the background (679 downregulated, 405 upregulated and 11,417 background genes). β values were compared between groups within each condition with pairwise two-sided Wilcoxon rank-sum tests and Benjamini-Hochberg correction and adjusted p values < 0.05 were considered statistically significant.

#### Histone modification analysis

Publicly available H3K27ac and H3K4me3 ChIPseq datasets generated in proliferating wildtype SH-SY5Y cells by Sengupta and colleagues (Sengupta et al. 2022) were used to characterize the basal chromatin state of protein-coding gene promoters. ChIPseq signals were quantified within promoter regions and associated with their corresponding genes. Genes were classified as upregulated, downregulated, or expressed based on the RNAseq analysis following AHDC1 depletion. Promoter-associated H3K27ac and H3K4me3 signal distributions were then compared across the three gene groups using pairwise Wilcoxon rank-sum tests. p values were adjusted for multiple comparisons using the Benjamini-Hochberg method, and adjusted p values < 0.05 were considered statistically significant.

#### Sequence analysis of the AHDC1 protein

The canonical sequence of human AHDC1 (UniProt Q5TGY3, 1,603 aa) was analyzed. Lys and Arg were considered positively charged and Asp and Glu negatively charged. Including His did not change the results; post-translational modifications were not considered. The fraction of charged residues was computed for residues 1-800 and 801-1,603, in 100-residue windows with a 50-residue step (the last window spanning residues 1,501-1,603), and, for visualization, in a centered 50-residue sliding window. Null distributions were generated from 10,000 random permutations of the full sequence, which preserve amino-acid composition while removing positional information. For each statistic, a z-score was computed and the corresponding p value was derived from the standard normal distribution. R-motifs were defined as R-X(n)-R with n ≤ 2 (Mitrea et al. 2016). Non-overlapping occurrences were counted by scanning the sequence from the N-terminus and pairing each Arg with the next Arg located within three positions. The number of R-motifs in the N-terminal half and in the whole protein was compared with the same 10,000 permuted sequences, using z-scores as above. Candidate NoDS elements were identified following previously described criteria (Mekhail et al. 2007) and (Audas et al. 2012). The full AHDC1 sequence was searched for arginine-rich elements of the form RR(I/L) and for hydrophobic triplets of the form Lh(L/V), where h is a hydrophobic residue (V, I, L, M, F or W); overlapping occurrences were allowed. Analyses were performed in R.

## DATA ACCESS

The DNA methylation microarray data generated in this study have been deposited in BioStudies/ArrayExpress under accession E-MTAB-17221. Raw RNAseq and ChIPseq data have been deposited in the European Nucleotide Archive (ENA) under project accession PRJEB114246. The mass spectrometry proteomics data have been deposited with the ProteomeXchange Consortium via the PRIDE partner repository under dataset identifier PXD081299. The BioStudies/ArrayExpress record E-MTAB-17221 is linked to the associated ENA sequencing project to facilitate access to the multiomics datasets generated in this study. The code developed for the immunofluorescence image analysis is available on Zenodo and GitHub at https://zenodo.org/records/25053502.

## ACKNOWLEDGMENTS

The authors would like to thank all researchers who made the data used in this work publicly available. Without their data, this study would not have been possible. We acknowledge that the research activity herein was carried out using the SISSA HPC infrastructure and the IIT HPC infrastructure. We acknowledge the encouragement, assistance, and financial support kindly provided by the Italian Xia-Gibbs Association, with special thanks to the President, Roberta Tino, as well as all the patients and their families. We are indebted to all the members of the RS and SG laboratories, as well as the IIT iRNA Flagship team. We extend our gratitude to the Genomics Facility of the Istituto Italiano di Tecnologia (IIT), the TIGEM Mass Spectrometry Facility, the medical genetics and cytogenomics group at the IRCCS Burlo Garofolo, the technical and administrative staff of SISSA and IIT, especially Diego Vozzi, Yeraldin Chiquinquira Castillo De Spelorzi, Christina Vlachouli, Helena Krmac, Federica Ferrero, Micaela Grandolfo, Jessica Franzot, Massimo Righi, Eva Ferri, Rosa Maria Cossu, Pio D’Adamo, Annamonica Bianco and Paolo Grumati. Funding: The project was funded by a 5×1000 donation to SISSA, a donation to SISSA from the Italian Xia-Gibbs Association and intramural funding from SISSA and IIT. This work was also supported by Fondazione Telethon and the Italian Xia-Gibbs Association (Telethon Seed Grant GSA25H007). Author contributions: Conceptualization by R.S. Methodology by R.S., G.R., S.B., L.G., A.M., A.P., L.L., A.A., A.F., S.S., M.V., A.I., A.S. Investigation by R.S., G.R., S.B., L.G., A.M., A.P., L.L., A.A., A.F., M.V., S.F., E.P. Formal analysis by S.B., L.G., A.M., A.P., L.L., A.A. Resources obtained by R.S., S.G., F.P., A.M., A.I. Project administration by R.S., G.R. Supervision by R.S., G.R. Funding acquisition by R.S. Writing of the original draft by R.S., S.B., L.G. Reviewing and editing by all authors.

## SUPPLEMENTAL FIGURES

**Supplemental Figure S1.**
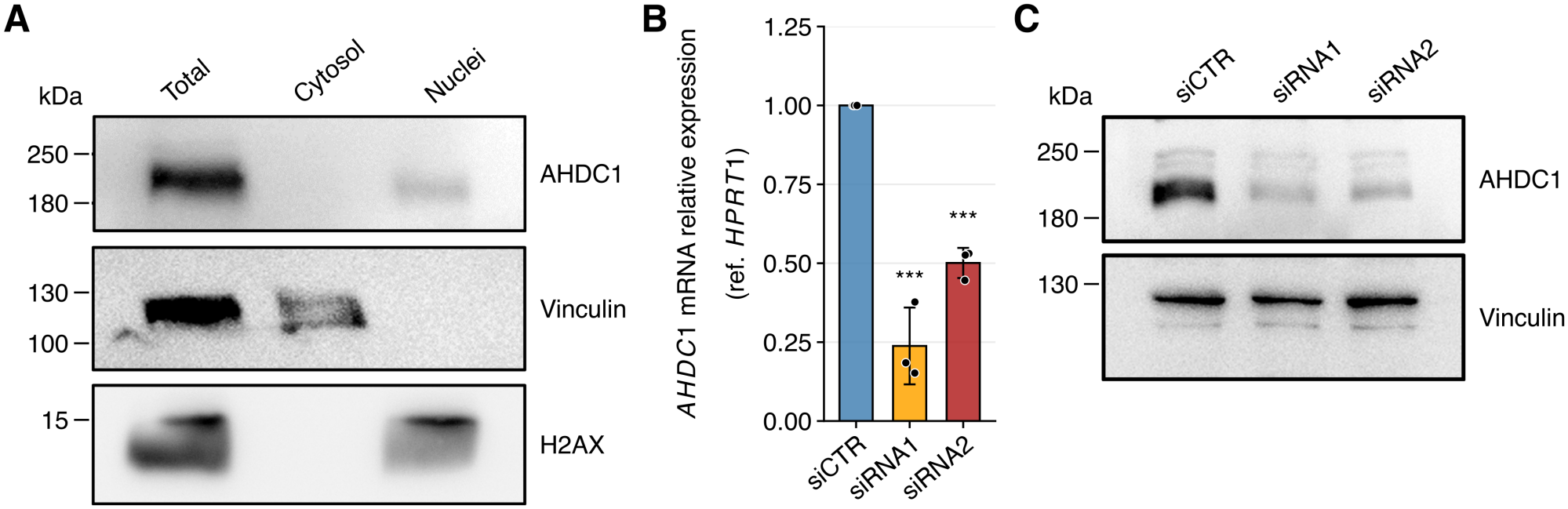
RT-qPCR and western blot analyses demonstrating AHDC1 silencing in SH-SY5Y cells. (A) Immunoblot of AHDC1 in total lysate and in cytosolic and nuclear fractions; vinculin and H2AX mark the cytosolic and nuclear fractions, respectively. (B) AHDC1 mRNA measured by RT-qPCR 72 h after transfection with siCTR, siRNA1 or siRNA2. Expression was calculated with the 2^−ΔΔCt^ method relative to HPRT1 and normalized to siCTR. Bars, mean ± SD; dots, independent experiments (n = 3). Two-sided Student’s t-test versus siCTR; (***) *p* < 0.001. (C) Immunoblot of AHDC1 72 h after transfection with siCTR, siRNA1 or siRNA2; vinculin, loading control. Molecular weight markers in kDa.

**Supplemental Figure S2.**
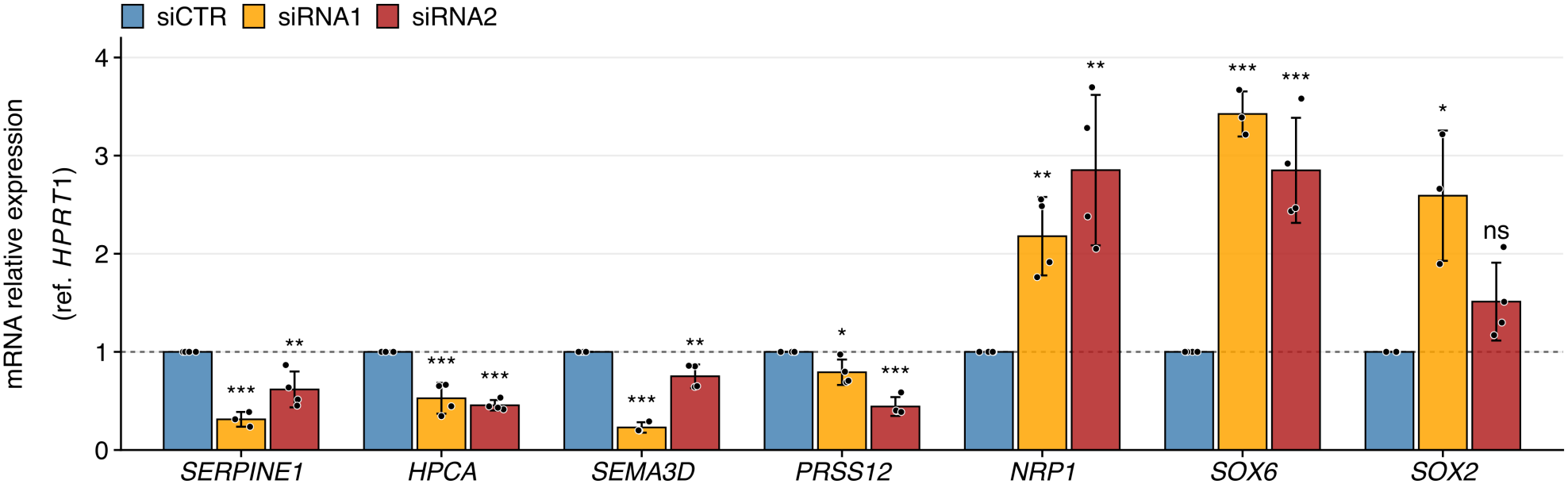
RT-qPCR validation of siRNA RNAseq results in SH-SY5Y cells. RT-qPCR of genes downregulated (SERPINE1, HPCA, SEMA3D, PRSS12) or upregulated (NRP1, SOX6, SOX2) in RNAseq after AHDC1 depletion. Expression was measured in SH-SY5Y cells 72 h after transfection with siCTR, siRNA1 or siRNA2. It was calculated with the 2^−ΔΔCt^ method relative to HPRT1 and normalized to siCTR. Bars, mean ± SD; dots, independent experiments (n = 3–4); dashed line, siCTR level. Two-sided Student’s t-test versus siCTR. (ns) *p* > 0.05; (*) *p* < 0.05; (**) *p* < 0.01; (***) *p* < 0.001.

**Supplemental Figure S3.**
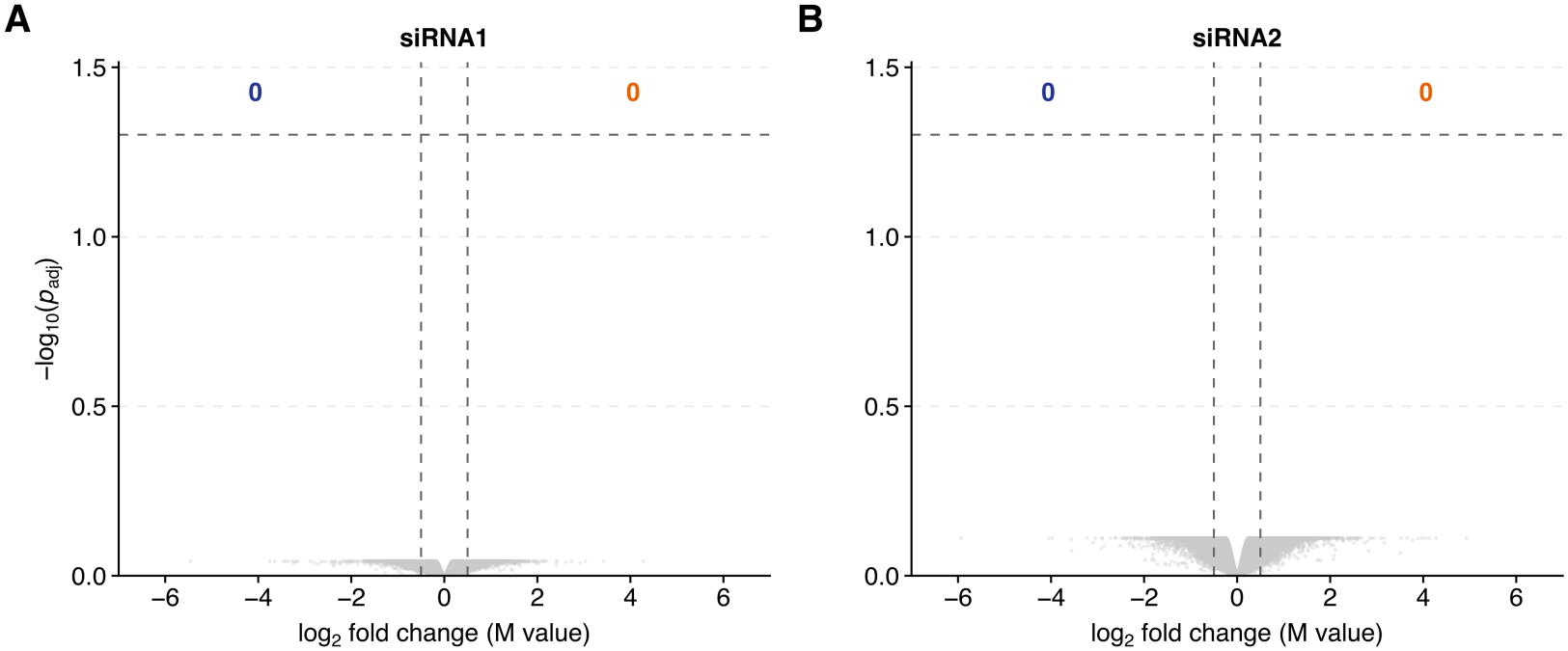
Differential DNA methylation analysis following AHDC1 depletion. Volcano plots of differential methylation (Infinium MethylationEPIC v2.0) for siRNA1 (A) and siRNA2 (B) versus siCTR (n = 3 per condition). Methylation was tested with limma on SWAN-normalized M values. Dashed lines, significance thresholds (Benjamini–Hochberg-adjusted *p* < 0.05; |log₂ fold change| > 0.5). No CpG passed both thresholds; numbers give the hypo- (left) and hypermethylated (right) CpGs.

**Supplemental Figure S4.**
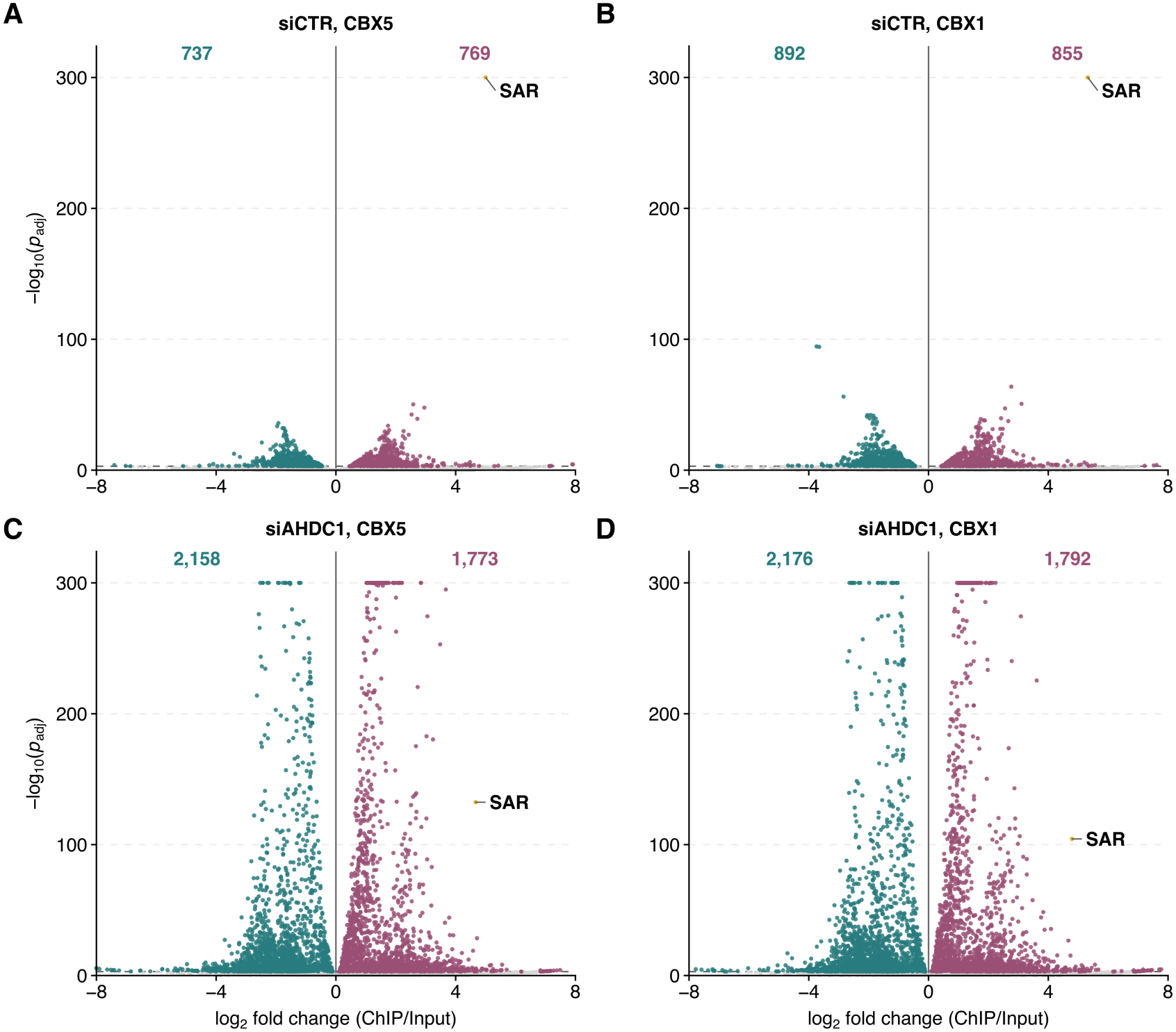
HP1 ChIP enrichment over Input at repetitive elements. Volcano plots of CBX5 (A,C) and CBX1 (B,D) ChIPseq signal relative to Input at RepeatMasker repeat families in siCTR (A,B) and siAHDC1 (C,D) cells. Enrichment was tested with DESeq2 (Wald test). Plum and teal, repeats significantly enriched or depleted relative to Input (Benjamini–Hochberg-adjusted *p* < 0.001); numbers give the repeats in each direction. The SAR satellite is shown in gold. Values of −log₁₀(adjusted *p*) above 300 are drawn at 300.

**Supplemental Figure S5.**
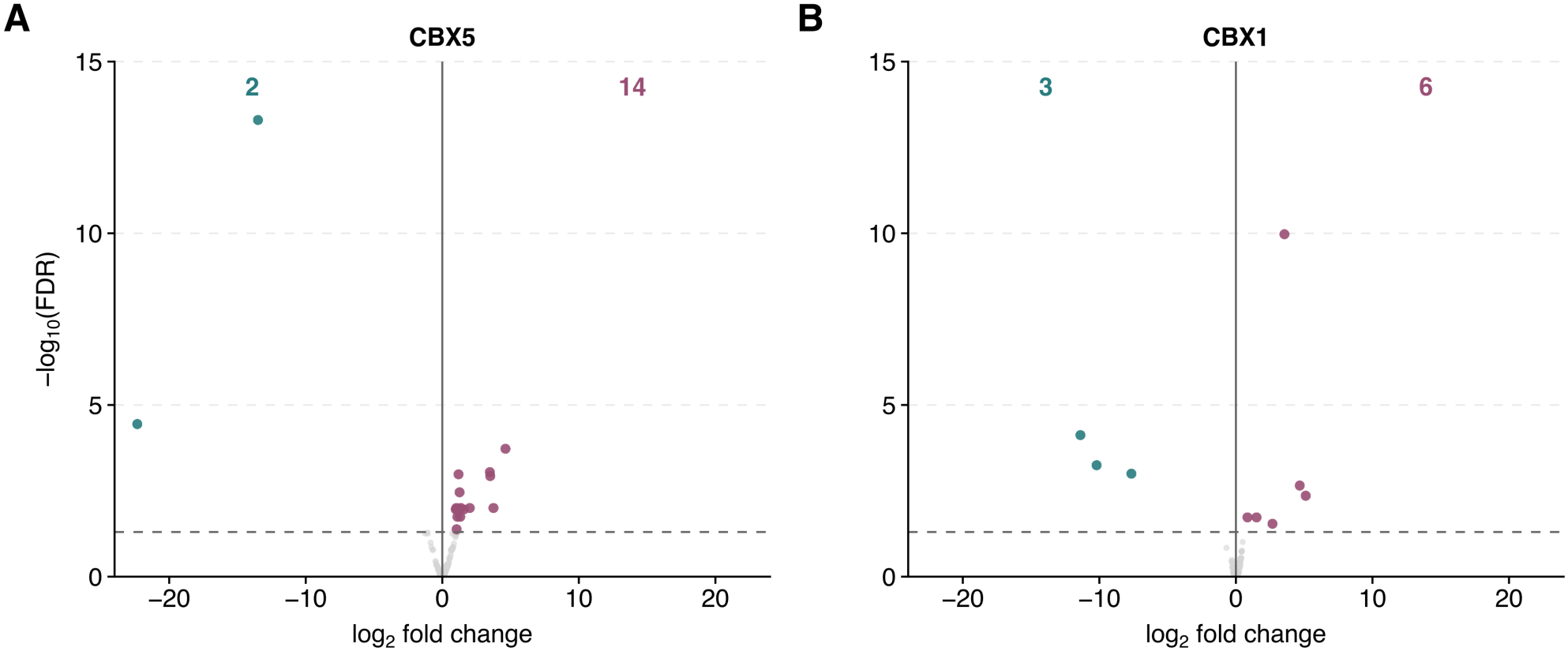
Canonical peak-based differential binding analysis of HP1 ChIPseq. Volcano plots of CBX5 (A) and CBX1 (B) broad peaks called with MACS3 against matched Input, siAHDC1 versus siCTR. Differential binding was tested with DiffBind (DESeq2). Plum and teal, peaks with significantly higher signal in siAHDC1 or siCTR (FDR < 0.05; dashed line); numbers give the significant peaks in each direction.

**Supplemental Figure S6.**
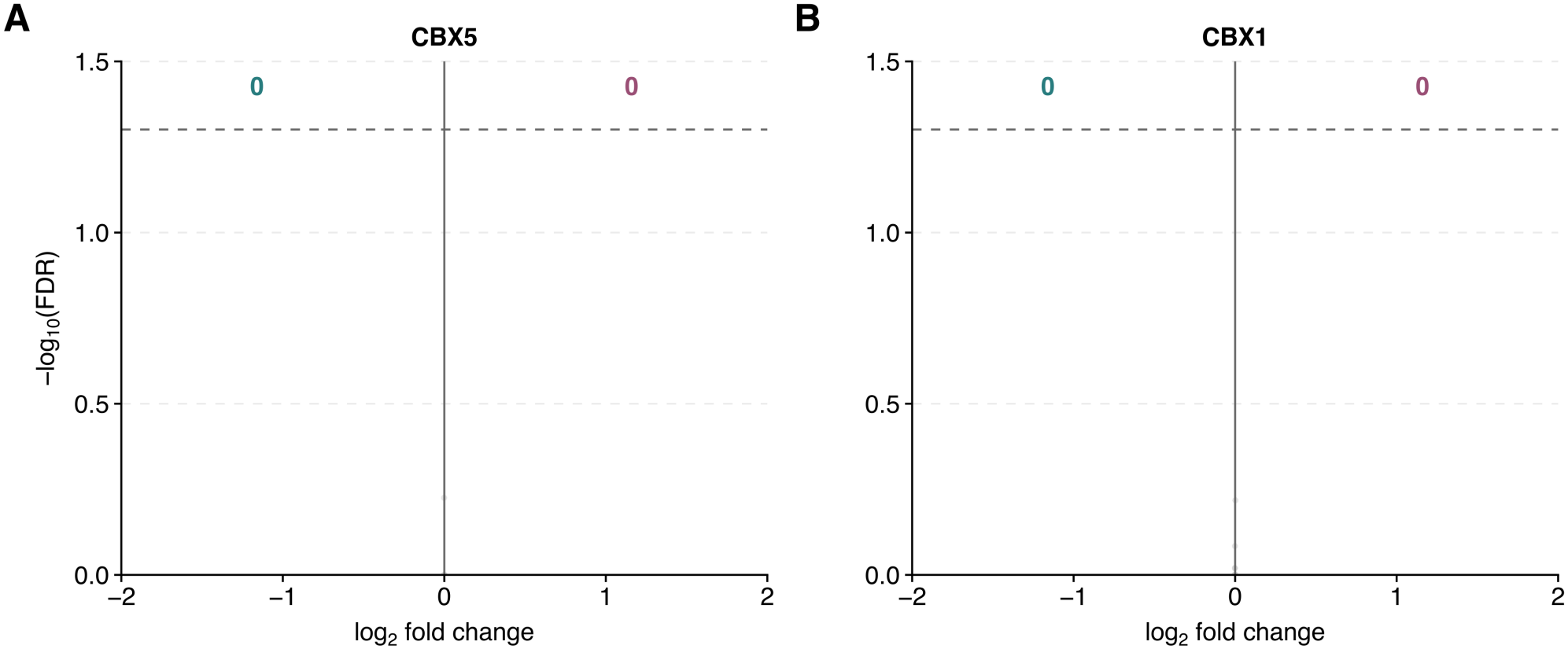
Canonical peak-based differential binding analysis of HP1 ChIPseq without Input. Volcano plots of CBX5 (A) and CBX1 (B) peaks, siAHDC1 versus siCTR, analyzed as in Supplemental Figure S5 but without using the Input signals. No peak reached FDR < 0.05 (dashed line).

**Supplemental Figure S7.**
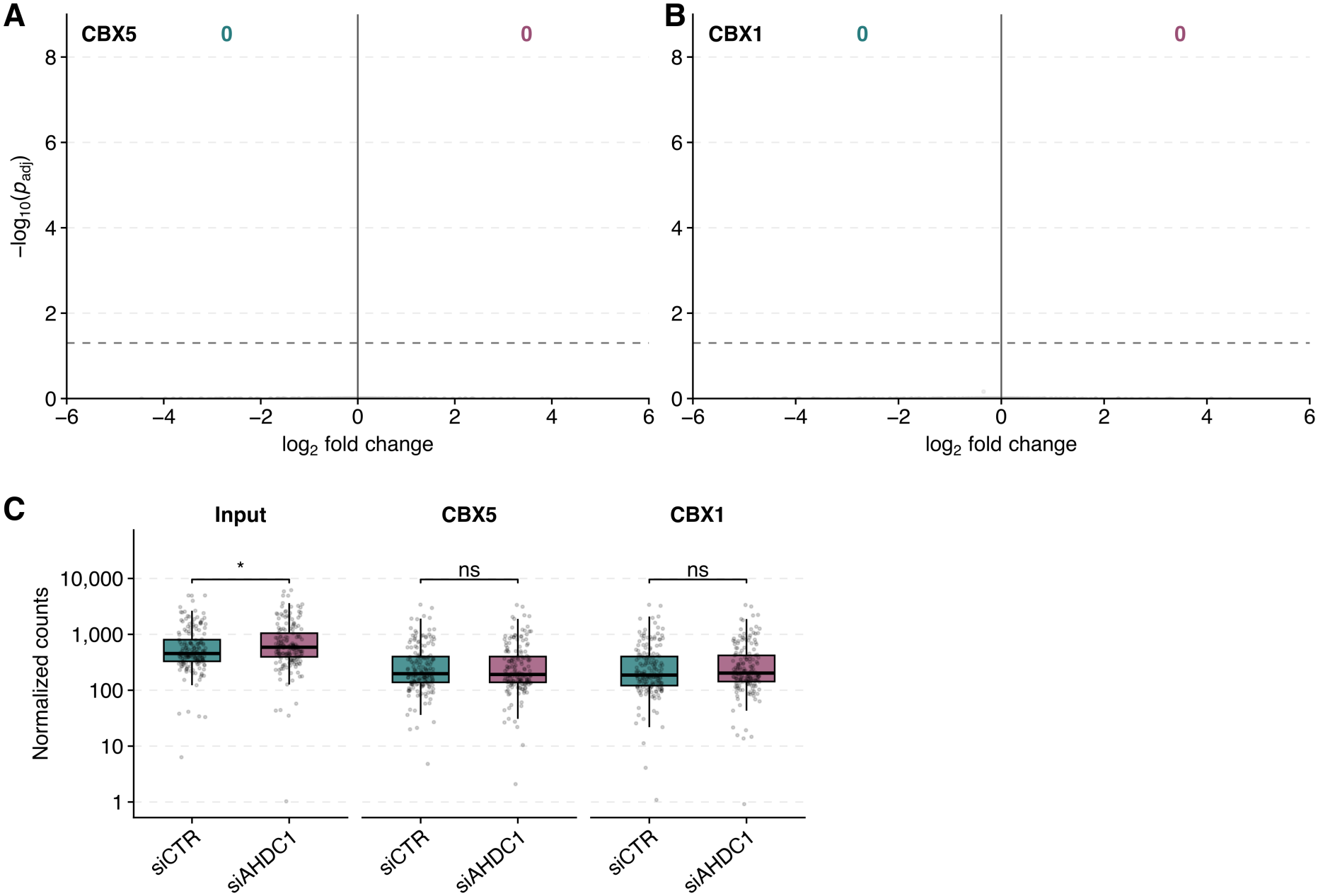
HP1 ChIPseq coverage in 100-kb windows and at ribosomal protein genes. (A,B) Differential CBX5 (A) and CBX1 (B) ChIPseq coverage in 100-kb windows, siAHDC1 versus siCTR. Coverage was tested with DESeq2 (Wald test); no window reached Benjamini–Hochberg-adjusted *p* < 0.05 (dashed line). (C) Normalized Input, CBX5 and CBX1 counts at ribosomal protein genes in siCTR and siAHDC1 cells (log scale). Box plots show median and interquartile range; dots, individual genes. Two-sided Wilcoxon rank-sum test; (ns) *p* > 0.05; (*) *p* < 0.05.

**Supplemental Figure S8.**
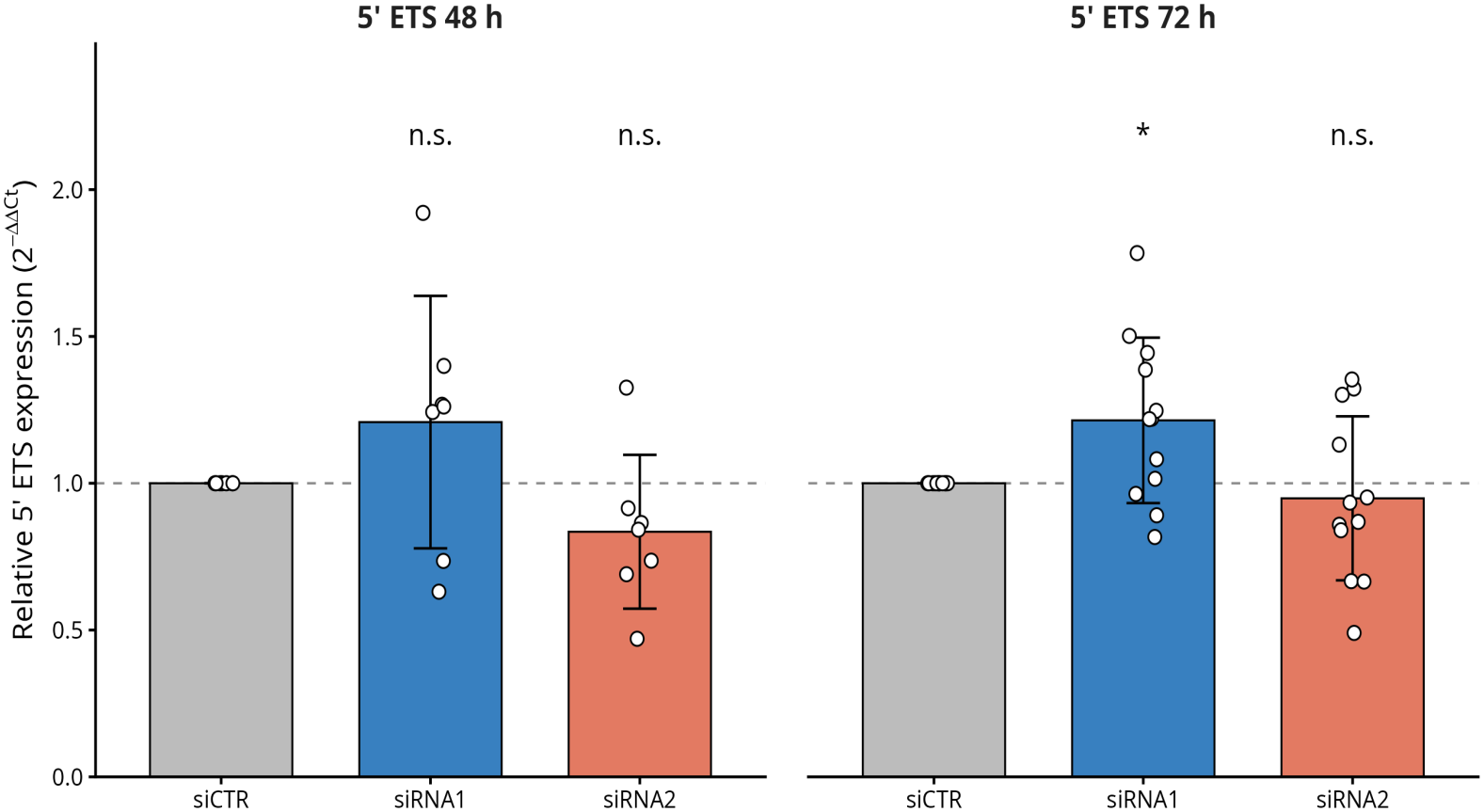
RT-qPCR of 5’ ETS at 48 and 72 hours after *AHDC1* silencing. (n.s.) *p* > 0.05; (*) *p* < 0.05. Expression was measured in SH-SY5Y cells at 48 and 72 h after transfection with siCTR, siRNA1 or siRNA2. It was calculated with the 2^−ΔΔCt^ method relative to beta-ACTIN and normalized to siCTR. (ns) *p* > 0.05; (*) *p* < 0.05.

